# Designed Binders for Therapeutic Modulation of Tau

**DOI:** 10.64898/2026.12.05.771650

**Authors:** Caixuan Liu, Hannah L. Han, Emil Axell, Stephanie M. Adaniya, Lexie E. Berkowicz, Yunxuan Zhang, Vanessa L. Nguyen, Shrutika Sansaria, Jacob Jensen, Meaghan Van Alstyne, Misa Baum, Jiapeng Wei, Junho Bang, Asim K. Bera, Alex Kang, Miriam K. Simma, André C. Michaelis, Louisa Grauvogel, Ewa A. Andrzejewska, Tanushree Agarwal, Alicia Gonzalez Diaz, Lei Ortigosa-Pascual, Georg Meisl, Ella S. Haefner, Sebastian Kenny, Nora McNamara-Bordewick, Xinting Li, Rongqing Yuan, Mohammed O. Ahmed, Johnny Mendoza, Hannah Nguyen, Nicole Roullier, Garrett Samuel Ruth, Carolina Moller, Mila Lamb, Stacey Gerben, Analisa Murray, Piper Heine, Green Ahn, Michele Vendruscolo, Qian Cong, Matthias Mann, Dongtak Lee, Roy Parker, Danny Sahtoe, Andrew C. McShan, Randal Halfmann, Sara Linse, Gyu Rie Lee, Brian Kraemer, Tuomas Knowles, David Baker

## Abstract

Tau aggregation, a hallmark of Alzheimer’s disease and other tauopathies, is driven by two short hexapeptide motifs, VQIINK and VQIVYK, within the microtubule-binding repeat domain. The intrinsic disorder of tau has made high-affinity selective targeting exceptionally difficult. Using deep learning-based protein design, we created compact binders that engage these sequence motifs with affinities ranging from 4 to 65 nM. The designs bind both monomeric tau and mature fibrils, potently inhibit tau fibril formation at substoichiometric ratios and promote disassembly of preformed fibrils *in vitro*. In cell models, the designs block fibril formation, and when engineered into bioPROTACs, lead to substantial tau clearance. Lipid nanoparticle delivery of binder-encoding mRNA showed reduction of phosphorylated tau in solution. These results establish *de novo* design as a programmable strategy for targeting the tau aggregation core and provide a foundation for developing next-generation therapeutics across the spectrum of tauopathies.

## Main

Tau is an intrinsically disordered protein that regulates microtubule stability and axonal transport in neurons^1,2^. Under pathological conditions, tau dissociates from microtubules and self-assembles into neurofibrillary tangles, toxic protein aggregates that propagate between cells through templated seeding and drive neurodegeneration in Alzheimer’s disease (AD) and related tauopathies^3–5^. Rather than adopting a single stable structure, tau continuously samples a dynamic ensemble of conformations, rendering traditional therapeutic strategies that rely on well-defined binding pockets largely inapplicable. Current strategies have focused on lowering tau expression with antisense oligonucleotides^6–8^, modulating tau aggregation with small molecules^9–13^, or targeting tau aggregates via peptides^14,15^, miniproteins^16^ and antibodies^5^. There remains a critical need for a programmable strategy to directly and selectively engage aggregation-driving motifs (Fig.1a).

Within the tau microtubule-binding region, the two highly conserved hexapeptide motifs PHF6 (^306^VQIVYK^311^) and PHF6* (^275^VQIINK^280^) exhibit strong β-strand propensity and are the primary nucleating elements of the ordered cross-β core of tau fibrils^17,18^. While both motifs are accessible in monomeric tau, PHF6 is buried within the ordered core of AD paired helical filaments, whereas PHF6* lies outside of it (Fig. 1a). We reasoned that recently developed methods for de novo design of proteins that recognize disordered sequences with high affinity^19–22^ could be adapted to design compact binders targeting these tau hexapeptide motifs. We set out to design such binders, and explore their capability for inhibiting tau fibril formation, promoting disassembly of preformed fibrils, and reducing pathological tau accumulation (Fig. 1b, c).

**Figure 1.**
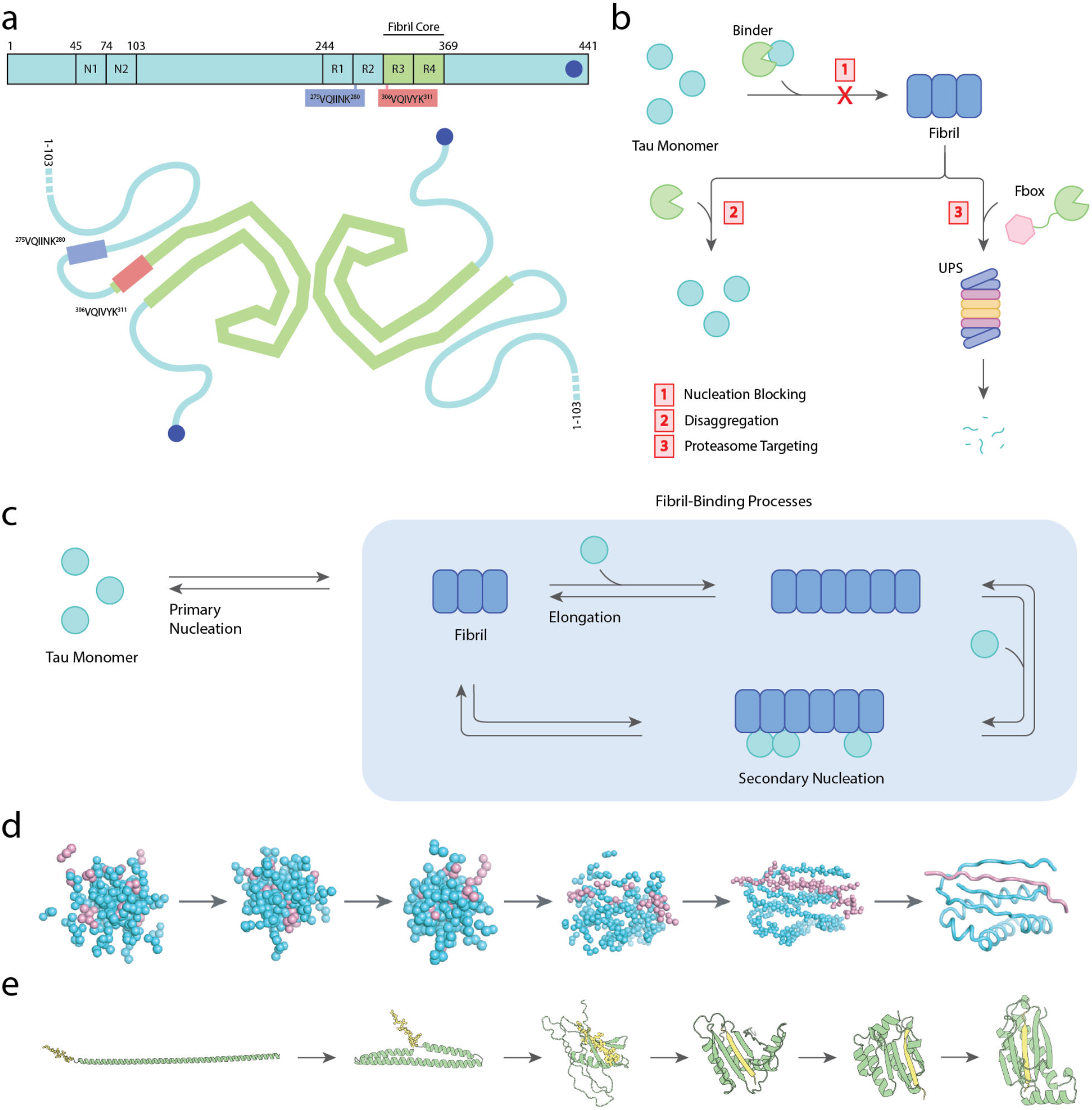
Design concept. **a**. The AD fibril structure, with the fibril core highlighted in green. Targeted PHF6 and PHF6* peptides are colored in blue and pink. **b**, Designed tau binders could function to (1) inhibit tau aggregation, (2) disaggregate oligomeric and fibrillar assemblies of tau into smaller species and (3) recruit tau to the ubiquitin-proteasome system for targeted degradation. **c**, Schematic illustrating the aggregation pathway of tau. Fibril-associated pathways are highlighted in the blue box. **d**, Example of RFDiffusion-based design trajectory (noise to denoised structure). **e**, Example of Hallucination-based design trajectory. The peptide and protein are modeled as a single chain to enhance packing interactions and separated after the trajectory is completed.

### Design of binders against the tau epitopes PHF6 and PHF6*

To design binders against PHF6 and PHF6* motifs, we included several flanking residues on either side of each hexapeptide to expand the interaction surface available for binder recognition (Methods). We used RFdiffusion with secondary structure specification to bias the extended target sequences toward β-strand conformations during binder generation (Fig. 1d)^19^, improving *in silico* success rates. For each target, 20,000-50,000 designs were generated and followed by sequence design with ProteinMPNN^23^. Designs were then filtered using AlphaFold2 (AF2) monomer and initial-guess prediction^24^ of the complex, together with Rosetta energy metrics. Top-ranked designs were tested either as sets of 30–50 individual genes for direct expression screening, or as a pool of ∼1,500 genes for yeast display and fluorescence-activated cell sorting (FACS, Methods). In parallel, we applied deep network hallucination^22^ with AF2 (Fig. 1e) to generate binder scaffolds surrounding the target sequence, sampling protein length, buried surface area, and the objective function weights (Methods; the peptide is flexible in these calculations as only the sequence is fixed). ProteinMPNN was then applied to diversify the protein sequence, and 24 designs with the highest AF2 confidence scores were selected for experimental characterization. Binders designed against PHF6 are named TBa-# (Tau binder, site a) and those designed against PHF6* are named TBb-# (Tau binder, site b).

Designs were expressed in *E. coli*, purified by nickel-affinity chromatography, and binding affinity was measured by biolayer interferometry (BLI). Among the RFdiffusion designs, TBb-1, TBb-2, and TBb-3 bound PHF6* with equilibrium dissociation constants (K_D_) of 7, 20 and 25 nM. TBa-1, TBa-2, TBa-4 and TBa-5 bound the PHF6 target with K_D_ values of 4, 21, 35 and 36 nM (Fig. 2a, b, Extended Data Fig. 1a, Supplementary Table 1,2). Among the hallucination designs, the tightest binder, TBa-3 (PHF6), had a K_D_ of 65 nM (Fig. 2a, Supplementary Table 1,2). Circular dichroism confirmed that all binders adopted α-helical folds consistent with their design models and were thermostable up to 95 °C (Extended Data Fig. 1b). The slow on-rate observed with BLI for TBa-2 and TBa-3 suggests a conformational change upon peptide binding, consistent with the pronounced spectral changes observed by CD and NMR spectra for TBa-3 (Extended Data Fig. 1c, d).

**Figure 2.**
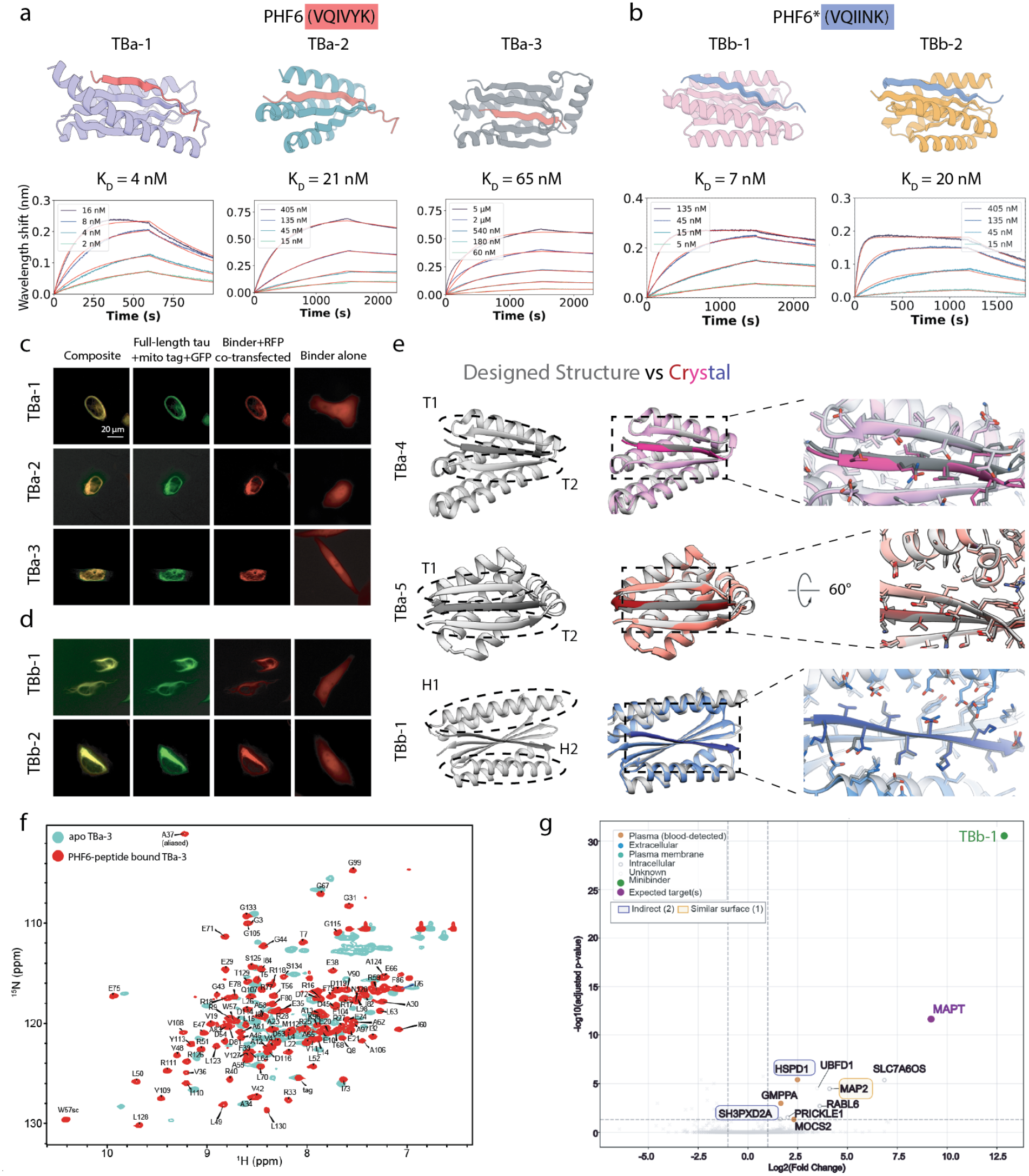
Design of tau PHF6 and PHF6* motif binders. **a**,**b**, Computational design models and BLI measurements of designed binders of (**a**) PHF6 and (**b**) PHF6*. Binding affinities were estimated from the rate constants obtained by global fitting of the association and dissociation phases. **c**,**d**, Colocalization of PHF6 binders TBa-1, TBa-2 and TBa-3 (**c**) and PHF6* binders TBb-1 TBb-2 (**d**) with their full-length targets in HeLa cells. **e**, left, Design model (gray) of TBa-4, TBa-5 and TBb-1 in complex with PHF6 or PHF6* targets. The α/β subdomains T1 and T2, which form the binding grooves in TBa-4 and TBa-5, and α-helices H1 and H2, which buttress the target strand in TBb-1, are indicated by dashed ellipses. Middle, overlay of each design (grey) with its crystal structure for TBa-4, TBa-5 and TBb-1, respectively. Right, zoom-in view of the boxed binding pocket, with side chains shown as sticks. **f**, 2D ^1^H-^15^ N amide HSQC spectra of U-[^15^N,^13^C]-labeled 580 µM TBa-3 in the apo state (cyan) and in the presence of PHF6 peptide (red). NMR assignments of the PHF6-bound state are noted. Spectra were acquired at a ^1^H field of 800 MHz at 25°C. **g**, Proteome-wide selectivity of TBb-1 by AP-MS. Tau (MAPT, purple) is the most enriched protein after the binder itself (green); other proteins are colored by annotated subcellular localization.

### Tau binders colocalize with tau in cells

To assess target engagement in a cellular environment, we performed fluorescence colocalization experiments using full-length tau (2N4R isoform) fused to EGFP and a mitochondrial localization signal, together with mScarlet-tagged binders. In this assay, tau is anchored to mitochondria; binders that engage tau are consequently recruited to the mitochondria, producing overlapping EGFP and mScarlet signals. We observed strong colocalization for all tested binders targeting both the PHF6 (TBa-1-5) and PHF6* motifs (TBb-1-3), demonstrating that these proteins fold correctly and engage full-length tau in mammalian cells (Fig. 2c, d, Extended Data Fig. 1e).

### Structural analysis of designed complexes

We determined crystal structures of the PHF6-binding designs TBa-4 and TBa-5 and the PHF6*-binding design TBb-1 in complex with their target peptide motifs at resolutions of 2.38, 2.04 and 2.35 Å, respectively (Fig. 2e, Supplementary Table 3). In the TBa-4 and TBa-5 design models, the PHF6 peptide adopts a β-strand conformation and is accommodated within a cleft formed by two α/β subdomains of the binder, where it pairs with two adjacent binder β-strands. In the TBb-1 design model, the PHF6* peptide adopts a β-strand conformation and forms an edge strand of an extended binder β-sheet. Two α-helices pack against each face of the β-sheet, with one helix on each face buttressing the target strand structure. All three crystal structures closely recapitulated their corresponding design models, with the target peptides adopting the intended β-strand conformations and the interface residues closely matching their designed positions (Fig. 2e, Supplementary Table 4).

To characterize the structure and peptide binding of designs in solution, U-[^15^N,^13^C]-labeled TBa-3 was prepared and titrated with unlabeled (natural isotopic abundance) PHF6 peptide. 2D ^1^H-^15^N HSQC NMR spectra of both apo and PHF6 peptide-bound TBa-3 were of high quality and exhibited excellent chemical shift dispersion, indicative of well-folded proteins (Fig. 2f). Upon addition of PHF6 peptide, TBa-3 exhibited pronounced NMR peak sharpening, substantial chemical shift perturbations, and the appearance of new peaks (Extended Data Fig. 1d). These spectral changes support binding of PHF6 peptide and suggest that ligand engagement substantially alters the design conformation (Fig. 2f). Using sequential assignment strategies based on triple-resonance NMR experiments, 93% of the backbone resonances for PHF6 peptide-bound TBa-3 were assigned (Fig. 2f). TALOS-N derived secondary structure index (SSI) and random coil index order parameter (RCI-S^2^) values provide direct evidence supporting the expected structure of the TBa-3 design model (Extended Data Fig. 1g). Through-space nuclear Overhauser effect (NOE) contacts between backbone amide protons in PHF6 peptide-bound TBa-3 were consistent with the design model secondary and tertiary structure, providing evidence that the PHF6/TBa-3 complex adopts the intended fold (Extended Data Fig. 1h). The solution NMR structure of PHF6 peptide-bound TBa-3 was determined, although the bound peptide itself could not be modeled for lack of NMR-derived restraints on its orientation. The resulting NMR ensemble was highly convergent (Cα RMSD = 0.56 Å) and adopted a tertiary fold with reasonable agreement with the AF2 prediction (Cα RMSD = 3.86 Å) (Extended Data Fig. 1i,j). Together, the NMR and crystallographic data demonstrate that the *de novo* designed tau peptide binders form stable, well-folded peptide-bound structures, providing structural validation of the overall design approach.

### Binding specificity

To assess selectivity, we performed an all-by-all BLI screen of eight tau binders against 15 amyloidogenic and disordered peptide sequences (Extended Data Fig. 2, Supplementary Table 5). The binders were largely selective for their intended targets. Among the PHF6*-targeted binders, TBb-2 and TBb-1 showed cross-reactivity with PHF6, whereas TBb-3 showed much weaker response. Binding to a few other peptides was also observed, generally with modest responses (Extended Data Fig. 2).

To assess proteome-wide selectivity, we performed affinity-purification mass spectrometry (AP-MS) with five highest-affinity tau binders: TBa-1, TBa-2, TBb-1, TBb-2 and TBb-3. Enrichment was assessed against a reference set comprising lysate-only controls and more than 100 parallel pulldowns using binders against unrelated targets. Recombinant tau (MAPT), spiked into pooled human cell lysate at low nanomolar concentrations, was significantly enriched by all five tau binders, with the number and identity of additional co-enriched proteins varying among designs (Extended Data Fig. 3a, b). Protein-interaction network analysis indicated that some hits were predicted to be direct or indirect interaction partners of tau (Methods, Extended Data Fig. 3). TBb-1 showed the highest proteome-wide selectivity, strongly enriching tau over all other proteins (Fig. 2g).

### Effect of binders on heparin-induced tau fibrils

To evaluate whether the binders could inhibit tau fibril formation, we first probed the heparin-induced aggregation of full length 2N4R tau (Supplementary Table 6). At 1:1.3-1:4 molar ratios of binders TBb-1, TBb-2, TBb-3 and TBa-3 to tau, the binders were able to significantly inhibit the aggregation kinetics. Both PHF6 and PHF6*-targeting binders were observed to inhibit aggregation to approximately the same degree, likely by shifting the equilibrium towards the monomer through monomer stabilization, with some smaller further contributions from fibril-related processes (Extended Data Fig. 4a, b).

We next investigated the effect of the binders on preformed heparin-induced 1N4R and 2N4R tau fibrils (Supplementary Table 6). PFFs were incubated with the designs, then pelletted by centrifugation to separate free and aggregated tau species. Pellet and supernatant fractions were analysed by SDS-PAGE and Western blotting. At equimolar (1:1) binder:tau ratios, TBa-1, TBa-2 and TBa-3 released tau into the solution. At substoichiometric (1:2 and 1:4) binder:tau ratios, TBa-2 and TBa-3 released tau into the solution (Fig. 3a). Quantification of Western blots confirmed dose-dependent release of tau from full-length fibrils by TBa-2 and TBa-3 (Fig. 3a, b, Supplementary Table 7). No release was observed for TBb-2 and TBb-3 (Extended Data Fig. 5a, b). Negative-stain electron microscopy of the same binder-treated samples showed that the long 1N4R fibrils observed in untreated controls were largely replaced by low molecular weight species and smaller amorphous aggregates, providing evidence of binder-mediated fibril disassembly (Fig. 3c).

**Figure 3.**
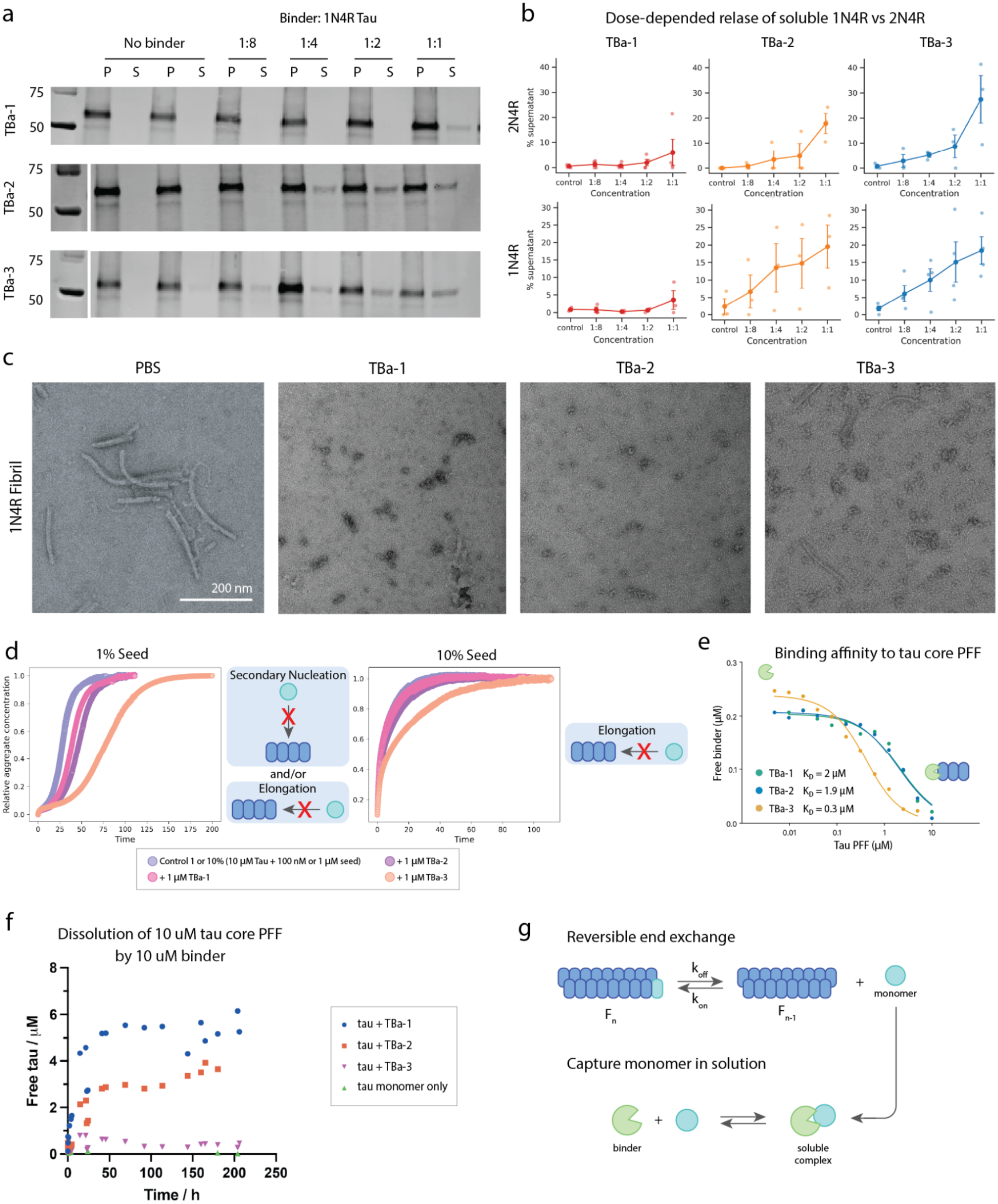
Inhibition of tau aggregation and dissolution of fibrils *in vitro*. **a**, Western blot experiment showing release of 1N4R tau into supernatant (S) fraction from pellet (P) fraction at 1:4, 1:2, 1:1 ratios of binder to tau. **b**, Quantification of dose-dependent release of tau in solution from SDS-PAGE/western blot experiments. **c**, nsEM images of 1N4R tau in PBS vs binders. In the PBS control, 1N4R tau forms long fibril species while incubation of TBa-1 (1:1, 24 hrs), TBa-2 (1:1 Binder:Tau, 24 hrs), and TBa-3 (4:1, 48 hrs) leads to dissolution into smaller, amorphous tau species. **d**, ThT aggregation experiments for binders TBa-1, TBa-2, and TBa-3 under low seed (left) and high seed (right) conditions. 1 µM binder against 10 µM of tau304-380(C322S) with 1% or 10% seed. **e**, Apparent binding affinities of binders TBa-1, TBa-2, and TBa-3 for tau PFFs, measured by HPLC depletion with apparent affinities annotated. **f**, Release of free tau monomer from tau core PFF. TBa-1 and TBa-2 promoted dissociation, while TBa-3 had little effect. **g**, Proposed mechanism for binder-mediated fibril dissolution. (Top) Fibril ends exchange reversibly with the monomer pool in solution, interconverting between F_n_ and F_n-1_ and free monomer. (Bottom) Binders capture released monomer as a complex in the solution phase, depleting the free pool and shifting the exchange equilibrium toward net depolymerization.

The observation that the tested PHF6*-targeting designs inhibit fibril formation, but do not disassemble fibrils suggests that they destabilize transient species critical to assembly but not the final fibril.

### Effect of binders on core fragment tau *in vitro*

To further investigate the mechanism by which the PHF6 binders modulate tau aggregation, we used the tau304-380 (C322S) fragment, which encompasses the ordered amyloid core of AD paired helical filaments (PHFs) and aggregates spontaneously in the absence of heparin^25,26^. All binders inhibited tau aggregation under unseeded conditions. Pronounced inhibition persisted at substoichiometric binder:tau ratios, down to the lowest tested (1:40). This suggests that in addition to sequestration of monomeric tau, the binders have the ability to interact with the aggregates (Extended Data Fig. 4c, d).

To dissect the underlying mechanisms of inhibition, we next performed seeded aggregation experiments at different concentrations of preformed fibril seeds^25,27^. Aggregation kinetics are governed by three principal microscopic processes: primary nucleation, secondary nucleation, and fibril elongation. In the seeded growth regime but at low seed concentrations, primary nucleation is largely bypassed, and aggregation is dominated by secondary nucleation and fibril elongation. As the seed concentration increases, the contribution of secondary nucleation progressively diminishes, leaving fibril elongation as the dominant process. At 1% seed, binders TBa-1, TBa-2 and TBa-3 showed strong inhibition, indicating inhibitory effects on secondary nucleation (Fig. 3d). In contrast, only TBa-3 retained clear inhibition at 10% seed, indicating inhibitory effects on fibril elongation (Fig. 3d).

These kinetic data indicate that the inhibitory effects cannot be explained by monomer sequestration alone, suggesting direct interactions with fibrillar or higher-order aggregated species. We employed two complementary approaches to characterize these interactions: microfluidic diffusional sizing (MDS) to measure binding in solution^28^ and a high-performance liquid chromatography (HPLC) based fibril depletion assay^26^. Given the strong kinetic evidence for fibril engagement by TBa-3, we first examined this binder by MDS. A titration series demonstrated binding to fibrils at an estimated K_D_ of 1 µM (Extended Data Fig. 4e). To compare fibril binding across designs at higher throughput, we used the HPLC-based depletion assay. A fixed concentration (0.25 µM) of TBa-1, TBa-2, or TBa-3 was incubated with increasing concentrations of tau304-380 (C322S) preformed fibrils (PFFs). Following incubation and centrifugation, the concentration of free binder remaining in the supernatant was quantified via HPLC. All three binders showed concentration-dependent depletion from solution with increasing PFF concentration, consistent with direct fibril binding. Apparent affinities estimated using a 1:1 binding model ranged from 0.3 to 2 µM, with TBa-3 showing the tightest interaction (Fig. 3e).

Given their strong inhibition of fibril formation, we further investigated whether the binders could drive fibril disassembly. Equimolar mixtures of tau (10 μM, 304-380 C322S) PFFs and binder TBa-1, TBa-2 and TBa-3 (10 μM) were incubated at 37 °C, with aliquots pelleted and released tau in solution quantified by HPLC at successive time points. TBa-1 and TBa-2 produced potent dissolution, releasing free tau to plateau concentrations of approximately 5 μM and 3 μM, whereas TBa-3 had no measurable effect (Fig. 3f). Under identical buffer and temperature conditions, the solubility of this tau fragment is roughly 6 nM^29^, so the released tau exceeds the free monomer concentration that coexists with fibrils at equilibrium by roughly three orders of magnitude. Fibril ends undergo continuous reversible exchange with the free monomer pool; binders that capture released monomer likely deplete the free pool and shift this equilibrium toward net depolymerisation^30^ (Fig. 3g). The disaggregation activity of the binders is consistent with their apparent binding affinities for the PHF6 motif (K_D_ = 4, 21 and 65 nM for TBa-1, TBa-2 and TBa-3, respectively; Fig. 2a), supporting the idea that the binders are able to compete with the fibril for the monomer, and thus shift the monomer/fibril equilibrium to favour disaggregation.

Heparin-induced full-length fibrils differ from the core fragment in structure, and the flanking regions surrounding the core may alter both fibril stability and accessibility of PHF6 within the assembled state. Together, the in vitro data demonstrate that the binders engage tau across multiple aggregation states. They inhibit tau aggregation via monomer sequestration and fibril-associated processes. PHF6-targeting binders release tau from both core and full-length fibrils, while the tested PHF6*-targeting binders do not.

### Inhibition of fibril formation in cells

We next tested whether the binders could inhibit seeded tau aggregation in a cellular context using two complementary FRET-based assays.

In a HEK293 biosensor cell line stably expressing the tau repeat domain with P301S mutation (Supplementary Table 6), fused to cyan or yellow fluorescent protein, cells were transfected with plasmids encoding HaloTag-fused binders. Cells were then seeded with brain homogenate from P301S tau transgenic mice (Tg2541), and intracellular tau aggregation was quantified by flow-cytometric FRET analysis 24h later (Fig. 4a). Gating on Halo-positive cells, all binders substantially suppressed tau aggregation, reducing the FRET-positive population by approximately 75–90% and the integrated FRET density, a composite measure of aggregation burden accounting for both the fraction of aggregating cells and aggregate load per cell, by 80– 95% relative to the HaloTag-only control (Fig. 4b).

**Figure 4.**
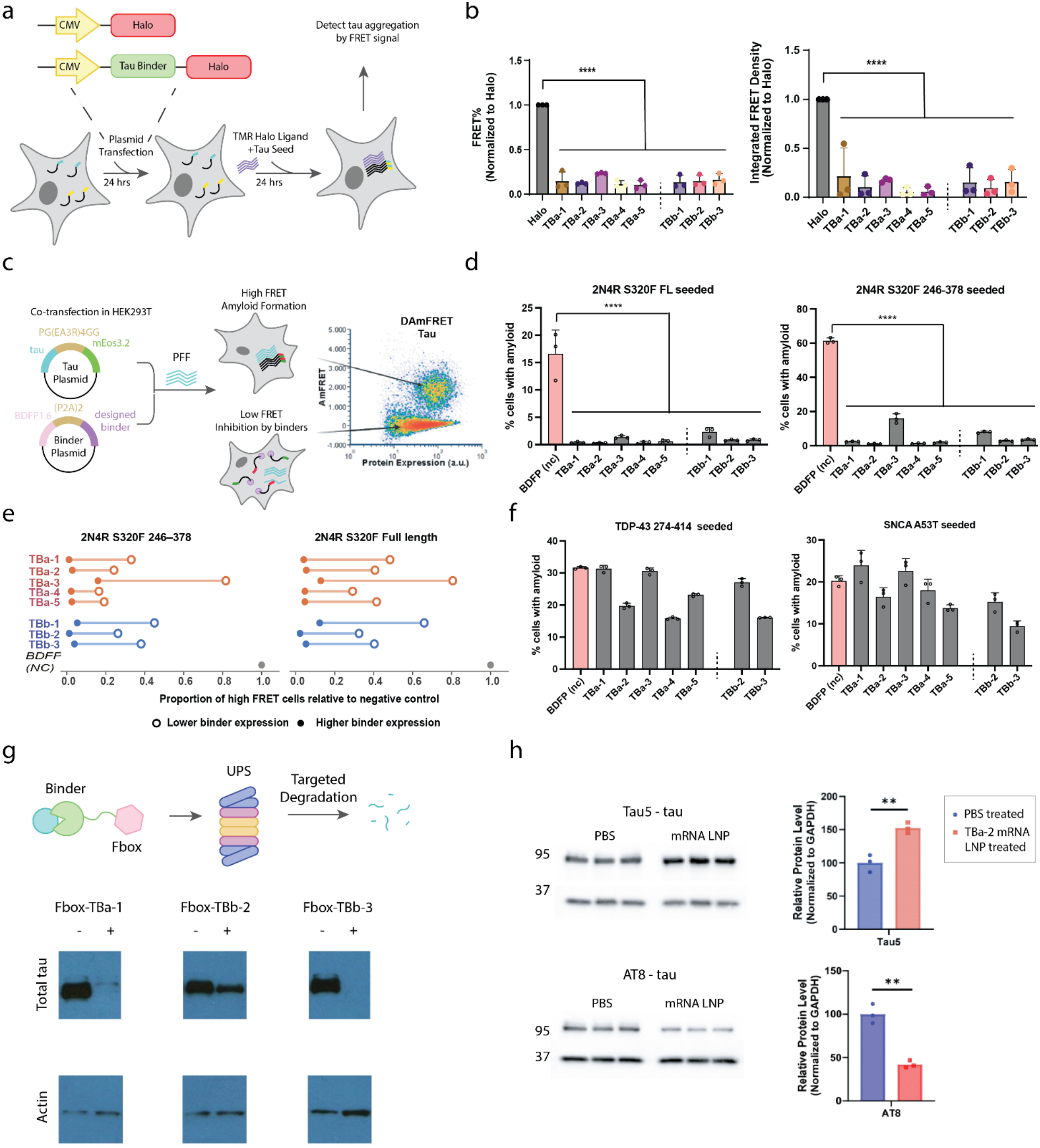
Inhibition of aggregation and targeted degradation of tau in cells. **a**, HaloTag assay to measure inhibition of tau fibril formation in HEK cells. **b**, Quantified inhibition of fibril formation via FRET% and Integrated FRET density. **c**, DAmFRET plot for tau aggregation in HEK cells (see Extended Data Fig. 6e). **d**, Inhibition of fibril formation for 2N4R S320F FL seeded and 2N4R S320F 246-378 seeded. **e**, Inhibition of seeded tau assembly, stratified by binder expression level. On the x axis, 0 indicates complete loss of the high-FRET population and 1 no effect. Values are means of the per-bin activities shown in Extended Data Fig. 6c,d, taken over the interval of the horizontal axis (Acceptor-A) in which all eight binders have data: Acceptor-A 10^2.03^–10^2.69^ (13 bins) for the S320F repeat domain and 10^2.03^–10^2.85^ (16 bins) for full-length 2N4R S320F tau, including only bins containing more than 20 cells. Open circles, low binder expression (group 1); filled circles, high binder expression (group 2) (Extended Data Fig. 6e). BDFP alone serves as the non-binding control and is one by definition. **f,** Effects of tau binders on seeded aggregation of TDP-43 (residues 274–414) and α-synuclein A53T. **g**, Fbox-binder fusions reduce total tau levels in cells; actin serves as a loading control. **h**, TBa-2 mRNA delivery via LNP increased total tau in solution (Tau5, p = 0.007) and decreased phosphorylated tau (AT8, p = 0.0059). Band intensities were normalised to GAPDH in the same lane, with the PBS group set to 100%; bars show the mean of three biological replicates (separately seeded and treated wells) within a single experiment. Unpaired two-tailed Welch’s t-test (for an independent replicate, see Extended Data Fig. 7). See Methods for quantification details.

We then used DAmFRET, a more quantitative assay for protein aggregation in cells^31^ to resolve inhibition as a function of both tau and binder expression levels. Each cell contributes a single point: its intracellular tau concentration on one axis and its FRET ratio, a readout of self-assembly, on the other (Extended Data Fig. 6e). To resolve effects on the different stages of assembly, we accelerated spontaneous aggregation using the pathogenic S320F mutation^32^. HEK293T cells co-expressing each binder with mEos3.2-tagged full-length 2N4R S320F or repeat domain 2N4R S320F tau were seeded with sonicated preformed P301S 2N4R fibrils (Fig. 4c, Supplementary Table 6). Every binder reduced seeded amyloid formation by both tau constructs (Supplementary Table 6), with reductions of approximately 85–98% and 74–98%, respectively, relative to the non-binding control (Fig. 4d). Without seed, full-length tau did not aggregate at any expression level, whereas the repeat domain aggregated above an intracellular tau threshold of approximately 10^2.82^ (Acceptor-A; Extended Data Fig. 6a, b); this spontaneous aggregation was likewise suppressed by the binders (Extended Data Fig. 6f).

Co-expression-resolved DAmFRET analysis^33^ separates seed-independent from seed-dependent tau assembly along the tau concentration axis and measures inhibition at each level of binder expression (Extended Data Fig. 6a-e). Below the 10^2.82^ threshold, the repeat domain does not nucleate de novo, so aggregation in this range can only have been initiated by the added seeds; inhibition here therefore reports effects on seed-dependent assembly. Cells in both seeded conditions were then stratified by binder expression level (Extended Data Fig. 6e), and inhibition activity was compared over a common window of tau expression (Acceptor-A from 10^2.03^ up to 10^2.69^ for the repeat domain — below the 10^2.82^ threshold — and up to 10^2.85^ for full-length tau). Within this window all eight designs inhibited seed-dependent assembly of both constructs, and inhibition increased with binder expression, with TBa-4 consistently the most effective (Fig. 4e). These data demonstrate that all designs inhibit tau seeding in a cellular context, while the in vitro kinetics provide additional insight into the underlying mechanisms.

To assess target specificity in cells, we additionally tested tau binders against seeded aggregation of TAR DNA-binding protein 43 (TDP-43, residues 274–414) and α-synuclein A53T. TBa-3 and TBa-1 did not reduce seeded aggregation of either off-target protein. The remaining binders reduced seeded aggregation of both by 11–50%, substantially less than their inhibitory effect on tau (Fig. 4f). These results indicate that the inhibitory activity of the binders is largely selective for tau, rather than a general, nonspecific suppression of amyloid formation.

### Tau binders fused to an F-box domain promote proteasomal degradation of tau

Having established how the binders interact with tau on their own, we next asked whether this recognition could be harnessed for targeted degradation. To direct tau to the ubiquitin–proteasome system (UPS), we fused each binder to an F-box domain^34^. In this architecture, the binder specifically targets tau while the F-box domain recruits the E3 ubiquitin ligase complex, driving ubiquitination of the bound tau and subsequent proteasomal degradation (Fig. 4g).

We expressed Fbox-tau-binder fusions for TBb-2, TBb-3 and TBa-1 in HEK cells stably overexpressing 1N4R tau and monitored cellular tau levels^35^. Fbox-TBb-3 and Fbox-TBa-1 markedly reduced tau levels relative to the parental HEK/tau cells expressing empty vector whereas Fbox-TBb-2 showed a more modest effect (Fig. 4g). These results establish the binders as modular targeting units. The same interaction that blocks aggregation and dissolves fibrils in vitro can be redirected, without redesign, to route tau into a degradative pathway. This extends their function from inhibition of assembly to active removal of the target.

### mRNA delivery of binders by lipid nanoparticle

Intracellular delivery remains one of the principal barriers for protein-based therapeutics for tau. As an initial test of deliverability, we packaged mRNA encoding TBa-2 into lipid nanoparticles (LNPs) and applied them to QBI-293 cells^36^. Following delivery, western blotting of the RIPA-soluble fraction showed increased Tau5-reactive tau and decreased AT8-reactive phosphorylated tau, both normalized to GAPDH, compared with PBS-treated controls (Fig. 4h). The increase in tau in solution is consistent with a possible shift from larger to smaller assemblies, while the reduced AT8 signal indicates less AT8-reactive phosphorylated tau in the solution fraction. These findings motivate further evaluation of mRNA-LNP delivery of tau binders for modulating pathological tau assemblies in animal models of tauopathies.

## Discussion

Our deep learning-generated binders engage the tau aggregation-driving PHF6 and PHF6* motifs with high affinity. Although PHF6 lies within, and PHF6* outside the ordered core of AD fibrils, the designs targeting both motifs strongly inhibit fibril formation of tau. Target motifs are likely exposed in the transient species, or in rapid equilibrium with species in which they are. The binders also dissolve preformed fibrils, likely by capturing monomer shed from fibril ends, shifting the exchange equilibrium toward depolymerization. Of the PHF6 targeting designs, TBa-1, which has the highest affinity for the monomer and rapid association kinetics, is the strongest inhibitor of primary nucleation and the most effective at dissolving core-fragment fibrils, likely by shifting the tau association/dissociation equilibrium towards the monomer species. In contrast, the tested PHF6*-targeting designs release no tau from full-length fibrils under conditions tested; engaging PHF6*, which lies outside the ordered fibril core, may leave the structural core intact.

The designs modulate tau fibril formation and degradation in cells. They suppress seeded aggregation in two independent assays, reducing the FRET-positive population by 75-90% in a HaloTag biosensor assay and seeded amyloid formation by 74-98% by DAmFRET. Targeting tau to the proteasome by fusing TBb-3 and TBa-1 to an F-box domain led to clearance of the majority of tau from cells. As an initial extension toward extracellular applications, purified binders did not measurably reduce metabolic viability in QBI-293 or SH-SY5Y cells following 24h of extracellular exposure at concentrations up to 1 µM (Extended Data Fig. 1f). Our initial results with mRNA-LNP delivery also provide preliminary support for the feasibility of intracellular delivery of tau binders. Further evaluation of their therapeutic potential will require in vivo studies in animal models of tauopathies. More broadly, our findings may inform future efforts to modulate the aggregation of other disease-associated proteins using designed binders.

## Methods

### Binder design using sequence input RFdiffusion

PHF6 targets included sequences ^303^GGSVQIVYKP^312^, ^305^SVQIVYKPVDLSKV^318^ and ³⁰³GGSVQIVYKPVDLSKV³¹⁸, whereas PHF6* target was ^271^GGGKVQIINKKLDL^284^. For the PHF6*\** target ^271^GGGKVQIINKKLDL^284^ and the PHF6 target ^303^GGSVQIVYKP^312^, we individually tested 48 and 33 candidates, respectively. Screening yielded multiple binders (Supplementary Table 1), among which TBb-2, TBb-3 and TBb-1 bound ^271^GGGKVQIINKKLDL^284^, whereas TBa-4 and TBa-5 recognized the PHF6 target. For two additional PHF6 sequences ^305^SVQIVYKPVDLSKV^318^ and ³⁰³GGSVQIVYKPVDLSKV³¹⁸, we selected ∼1,500 designs per target sequence for experimental evaluation.

Precise metrics cutoffs changed for each design campaign to get to an orderable set, but largely focused on interface pAE_interaction < 10, pLDDT > 90, number of hydrogen bonds > 11, RMSD < 0.5 Å, SAP score < 45 and Rosetta ddG < −40.

### Binder design using Hallucination

The peptide and protein were modeled as a single chain. In order to generate a scaffold that could form a peptide-binding cleft we calculated the solvent accessible surface area (SASA) via Rosetta. The protein length, SASA cutoff and weights of losses were adjusted to vary backbone generation. For final selection, binders with the lowest SASA and root mean square deviation (RMSD < 1.0) scores, and highest predicted local distance difference test (pLDDT > 90) were ranked. A final 24 designs were selected for testing in the wet lab.

### Computational time and hardware usage

A typical binder design task, generating an approximately 80–150 residue binder, each backbone design using RFdiffusion took approximately 25–30 s when run on a single NVIDIA RTX2080 or A4000 GPU, using one CPU core and approximately 8 GB of RAM. The subsequent sequence design step using ProteinMPNN was notably faster and less resource intensive, requiring less than 0.5 s per backbone on a standard CPU (for example, Intel Xeon E5-2680).

### Gene construction of designed binders

The designed protein sequences were codon-optimized for expression in *Escherichia coli*. Linear DNA fragments (eBlocks, Integrated DNA Technologies) encoding TBa-1,TBa-2, TBa-4, TBa-5, TBb-1,TBb-2 and TBb-3 with overhangs compatible with Golden Gate were cloned into the LM627 expression vector (Addgene #191551, LM627_MSG-AGGA-promoter-ccdb-TTCC-SNAC-his). The DNA fragment encoding TBa-3 was cloned into the LM1371 expression vector (MS-6×His-TEV-BsaI-ccdB-BsaI). Both vectors were used for protein expression in *E. coli*.

### Protein Expression and Purification

Proteins were expressed using TBII media (Mpbio) with supplemental 50x5052, 20 mM MgSO4, and a trace metal mix in BL21* DE3 *E. coli* cells. Proteins were expressed under antibiotic selection at 37°C overnight or at 27°C for 6 hrs and 22°C o/n and harvested after 16-20 hours by centrifugation.

Pellets were resuspended in lysis buffer (100 mM Tris pH 8.0, 200 mM NaCl, 50 mM Imidazole pH 8.0) supplemented with protease inhibitor tablets (Thermo Scientific) and Bovine pancreas DNaseI (Sigma-Aldrich) before lysis by sonication. 1 mM of TCEP was included in the lysis buffer as a reducing agent for designs with free cysteines.

Proteins were purified by nickel-affinity chromatography. Lysates were poured onto 500 uL-2 mL Ni-NTA beads (Qiagen). Beads were then washed with 2-4 mL of lysis buffer and eluted with 1-4 mL of elution buffer (20 mM Tris pH 8.0, 100 mM NaCl, 500 mM Imidazole pH 8.0). For TEV recognition site containing constructs, His_6_ tags were cleaved via dialysis of the IMAC elutions against 20 mM Tris pH 8.0, 100 mM NaCl solution overnight in the presence of TEV protease. Dialysis was followed by a second IMAC column to remove His_6_-TEV and uncleaved protein from solution. For proteins expressed using LM627, the C-terminal SNAC–His₆ tag was cleaved on-column overnight using SNAC cleavage buffer (100 mM CHES, 100 mM acetone oxime, 100 mM NaCl, 500 mM guanidine hydrochloride, pH 8.6) supplemented with NiSO₄. Cleaved proteins were collected in the flow-through, while the His₆-containing tags remained bound to the resin.

Single cysteine variants were purified as above to be labeled by Alexa647-maleimide (Thermo). Proteins were incubated with 10 fold molar excess of label in SEC buffer and protected from light overnight.

All protein preparations were followed by SEC purification on Superdex 75 Increase 10/300GL columns (Cytiva) using 20 mM Tris pH 8.0, 100 mM NaCl solution. 1-5 mM TCEP was included for designs with free cysteines (point mutations for maleimide labeling). For designs with substantial void volume peaks in addition to the monomeric peak, the monomer peak was pooled and reinjected. Following reinjection, the void peak was largely absent. Only these designs were pursued for further testing. SDS-PAGE and LC/MS were used to verify peak fractions. Proteins were concentrated to 0.5-10 mg/ml and stored flash frozen in liquid nitrogen for storage at -80 °C. Protein concentrations were determined by absorbance at 280 nm using a NanoDrop spectrophotometer (Thermo Scientific) using their extinction coefficients and molecular weights obtained from their amino acid sequences. Flash frozen aliquots were thawed at room temperature. All purification steps were performed at room temperature.

### Binding Affinity by BLI

BLI experiments were conducted at room temperature on an OctetRED96 or OctetR8 BLI system (ForteBio) in octet buffer (10 mM HEPES pH 7.4, 150 mM NaCl, 3 mM EDTA, 0.05% surfactant P20) supplemented with 0.1% w/v bovine serum albumin (SigmaAldrich). Streptavidin-coated biosensors (18-5019, Sartorius) were first equilibrated in octet buffer for >10 minutes. Chemically synthesized biotinylated peptides were immobilized onto the biosensors by dipping them in solution with 500 nM to 1 uM peptide solution until the response was roughly 60% of the maximum signal followed by a baseline step for 60 seconds in fresh buffer. Titration experiments were conducted at 25-27°C while rotating at 1000 rpm. Association signal was collected by dipping the sensors into wells with designed protein diluted with octet buffer followed by fresh buffer to collect dissociation signal. Baseline measurements of unloaded tips were subtracted from their matched measurement of the loaded tip. The hits were taken forwards for further titration experiments, for which concentration, association and dissociation times were chosen based on apparent affinity from the single-point screen. For cross-reactivity assays, biotinylated peptide was loaded onto the sensors to equal signal. Global kinetic fits were performed on buffer subtracted data assuming a 1:1 binding model, with k_on_ and k_off_ shared across all sensors within a titration series.

To prevent spontaneous aggregation and for ease of purification, peptides were expressed as fusion constructs containing either ubiquitin or GB1 (Supplementary Table 5).

### Circular Dichroism

CD spectra were recorded in a 1 mm path length cuvette at a protein concentration 0.4 mg ml^−1^ on a J-1500 instrument (Jasco). For temperature melts, data was collected at 222 nm between 4 and 95°C every 2°C, and wavelength scans between 190-260 nm at 10°C intervals starting from 4°C. Experiments were performed in 20 mM Tris pH8.0, 20 mM NaCl. The high tension (HT) voltage was monitored according to the manufacturer’s recommendation to ensure optimal signal-to-noise ratio for the wavelengths of interest.

### Yeast surface display

DNA encoding designed tau binder proteins were ordered as single-stranded synthetic oligos from Twist Bioscience and assembled using qPCR. The assembled library DNA was mixed with linearized pETCON3 plasmid and the resulting solution was transformed into competent *Saccharomyces cerevisiae* EBY100 yeast by electroporation. The yeast library was first sorted for expression, and any cells labeled by anti-c-Myc-fluorescein isothiocyanate (anti-c-Myc-FITC, Immunology Consultants Laboratory) were collected and then grown for 2-3 days in c-Trp-Ura selection media. For induction of expression, yeast cells were centrifuged at 4,000*g* for 5 min and resuspended in SGCAA medium supplemented with 0.2% (w/v) glucose at the cell density of 1 × 10^7^ cells per ml and induced at 30°C for 16–24 h. Cells were washed with PBSF (PBS with 1% (w/v) BSA) and labelled with biotinylated targets using two labelling methods: with-avidity and without-avidity labelling. For the with-avidity method, the cells were incubated with biotinylated target, together with anti-c-Myc fluorescein isothiocyanate (FITC, Miltenyi Biotech) and streptavidin–phycoerythrin (SAPE, ThermoFisher) for 15 minutes. For the without-avidity method, the cells were first incubated with biotinylated targets for 15 minutes, washed and secondarily labelled with SAPE and FITC for another 15 minutes. All original de novo design libraries were first sorted for two to three rounds under avidity labeling conditions to deplete non-binders, then carried through successive without-avidity sorts at stepwise decreasing target concentrations (1 µM to 0.16 nM) to enrich the highest-affinity binders. The target-bound yeast populations were collected and sequenced using the Illumina NextSeq kit.

### Tau expression and purification

Recombinant tau (1N4R/2N4R) was expressed in *E. coli* BL21(DE3) in auto-induction medium supplemented with 50 µg/mL carbenicillin for 24 h at 37°C. Cells were resuspended in 20 mM Tris-HCl pH 5.8, 100 mM NaCl and lysed by sonication on ice (10 s on /20 s off, 5 min total, 70% amplitude). Lysates were heated in a boiling water bath for 10 min with intermittent mixing, cooled on ice for 20 min, and clarified by centrifugation at 12,000 × g for 20 min at 4°C. Tau was precipitated from the cleared lysate by addition of ammonium sulfate to 45% saturation (0.264 g per mL of lysate), incubated on ice for 20 min and recovered by centrifugation at 12,000 × g for 20 min at 4°C. The pellet was resuspended in H2 buffer (50 mM HEPES, 25 mM NaCl, pH 7.4, filter-sterilised), aliquoted and stored at −80°C. Purity was assessed by SDS-PAGE with Coomassie staining and was routinely ≥95%, with no detectable low-molecular-weight peptide contaminants.

tau304–380_C322S was expressed in *E. coli* BL21(DE3 PlysS star) in overnight express medium (2.5 mM Na_2_HPO_4_, 2.5 mM KH_2_PO_4_, 12 mM (NH_4_)_2_SO_4_, 1 mM MgSO_4_, 0.1 g/L glucose, 0.4 g/L lactose, 1 g/L glycerol, 10 g/L NaCl, 10 g/L tryptone, 5 g/L Bacto yeast extract, 50 mg/L ampicillin, 30 mg/L chloramphenicol). In short, purification was done based on sonication, boiling, ion exchange, and SEC. Following purification, proteins were lyophilized and frozen for long-term storage. Details can be found in previous methods^25^.

### Cell culture and transient transfection

HeLa cells (from the American Type Culture Collection) were cultured in DMEM (11965-092, Gibco) at 37°C in a humidified atmosphere containing 5% CO_2_, supplemented with 10% (v/v) FetalClone II serum (SH3006603, Cytiva) and 1% penicillin–streptomycin (15140122, Thermo Fisher). Plasmids for binder–mScarlet and target-eGFP-mito-tag were synthesized and cloned by Genscript. HeLa cells were seeded at 70–80% confluency in a chambered coverslip with 18 wells (81816, ibidi). At the same time, HeLa cells were reverse transfected using Lipofectamine 3000 transfection reagent (L3000008, Thermo Fisher) according to the manufacturer’s protocol.

See sections ‘FRET-based tau aggregation assay in a tau-expressing reporter cell line’, ‘mRNA–LNP treatment’ and ‘DAmFRET analysis of binder activity against seeded tau amyloid formation’ for more details on cell culture for specific experiments.

### Preparation of tau seeds

1 mL of 20 uM of freshly prepared tau304-380(C322S) (20 mM NaP, 0.2 mM EDTA, pH 8) was left stirring for roughly 18 hours at room temperature. Similar to the tau purification, large batches of seeds were prepared to ensure consistency across replicate experiments.

For cell-based seeding experiments, tau brain homogenate was isolated from P301S transgenic mice. These seeds are biologically derived and pathologically relevant but compositionally complex. See sections ‘FRET-based tau aggregation assay in a tau-expressing reporter cell line’ and ‘DAmFRET analysis of binder activity against seeded tau amyloid formation’ for more information.

For heparin-induced tau aggregates, reactions contained 40 µM tau, 10 µM heparin sodium salt (H5515-25KU, Millipore Sigma, average MW 18 kDa) and 5 mM DTT in H2 buffer supplemented with protease inhibitor. Reactions (1 mL per well) were incubated in deep-well plates for 96 h at 37°C with shaking at 1,000 rpm. Aggregates were aliquoted and stored at −80°C. Before use, aggregates were collected by centrifugation at 20,000 × g for 30 min at 4°C, the supernatant was discarded to remove residual monomer, and the pellet was resuspended in H2 buffer containing protease inhibitor and incubated at 60°C for 45 min. Aggregate concentration was determined by A280 and is expressed as tau monomer equivalents.

### Other amyloid fibril and seed preparation

2N4R, 1N4R, and aggregation-prone tau304-380 (C322S) fragments were purified via the previous methods^25^. Aggregation was induced with brain homogenate, heparin or artificial tau seeds. α-Synuclein and Tau (2N4R P301S) PFF were purchased for DAmFRET experiments (StressMarq Biosciences). TDP-43 (311-414) fibrils were prepared by diluting lyophilized monomers in 6M GndHCl to a final concentration of 400uM. 19.2 µM TDP-43 monomer, 12.5% PEG8000, and 1 mM DTT were prepared in PBS without Mg^2+^ or Ca^2+^ and incubated in Tecan Infinite 200 Pro plate reader at 37°C for 72 hours with constant orbital shaking (6 mm amplitude, 141.9 rpm).

### Kinetic assay of fibril inhibition

Aliquots of lyophilized tau304-380(C322S) were resuspended in 6M GuHCl and purified on Superdex 75 Increase 10/300GL columns (Cytiva) immediately before use to ensure only monomer fraction was used while also exchanging into reaction buffer. Reactions were prepared in bulk and transferred to 96-well plates (Corning 3881) before adding seeds (percentage of the total protein concentration). Aggregation was measured via ThT fluorescence (excitation: 440 nm; emission: 480 nm) using FLUOstar plate readers.

### Global kinetic fitting

Normalized ThT fluorescence kinetics were analysed using AmyloFit with a numerical model describing primary nucleation, secondary nucleation and fibril elongation, together with binding on monomers and the inhibition of secondary nucleation and fibril elongation. Inhibitor-free datasets at unseeded, low and high seed concentrations were first fitted globally to estimate the rate constants kₙ, k₂ and k₊ and primary nucleation reaction order for tau aggregation, with the reaction order of secondary nucleation fixed at 0^25^. These rate constants and reaction orders were then held constant in all subsequent inhibition fits. For each inhibitor, datasets across all tested inhibitor concentrations and unseeded, low-seed and high-seed conditions were fitted simultaneously. Inhibition models were selected following the seed-dependent analysis and model-comparison workflow described by previous methods^37^. The selected models incorporated monomer inhibition and secondary nucleation inhibition for TBa-1, and monomer inhibition and elongation inhibition for both TBa-2 and TBa-3. For each targeted process, the inhibitor dissociation constant was fitted globally, while the association rate constant was fixed at a high value to approximate rapid binding.

### High-performance liquid chromatography

Binding to tau PFFs was quantified using a HPLC based depletion assay. Binder was held at a constant concentration and incubated with a titration series of tau PFFs in a total reaction volume of 200 µL. Samples were incubated for 30 min at room temperature under gentle rocking before being centrifuged at 20,000 × g for 30 min in an Eppendorf Centrifuge 5424 to sediment the fibrils and fibril associated binder. Next, 100 µL of the supernatant was carefully transferred to a 96-well plate (corning, 3686) for HPLC analysis. Samples were kept in the HPLC autosampler at 10°C until injection. The free binder was quantified using a Shimadzu Nexera X3 HPLC system. Samples were injected onto a BIOshell A160 Peptide CN reversed-phase column (66966-U, Sigma-Aldrich) at 60°C. Analytes were eluted with a 10 min linear gradient from 5 to 95% acetonitrile in an aqueous mobile phase containing 0.1% trifluoroacetic acid (TFA), at a flow rate of 0.5 mL min⁻¹ the chromatograms were recorded with UV absorbance at 205 and 280 nm. For each binder, a standard curve was made from a dilution series of known binder concentrations and analysed using the same HPLC method. The binder concentration in the supernatants were quantified using the integrated peak area using the corresponding standard curves. The free binder concentrations were then plotted as a function of total tau PFF concentration and fitted by nonlinear regression in Prism 10 using the binding model:

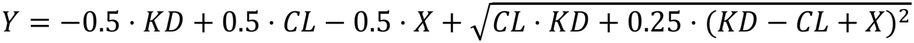

where (Y) is the concentration of free binder measured in the supernatant, (X) is the total tau PFF concentration expressed in tau monomer equivalents, (CL) is the total binder concentration, and (KD) is the fitted dissociation constant. Because the concentration of accessible binding sites within the fibril is not independently known, the resulting values are reported as apparent (KD) values.

For some binders the measured free binder concentration at low fibril concentrations was lower than the calculated starting concentration. This likely reflects partial loss of binder in solution during incubation and sample processing, for example through adsorption to plastic surfaces such as tubes, and the plates during the HPLC autosampler. These losses could potentially be mitigated by shortening the incubation time with tau fibrils and reducing the number of points in the titration, thereby decreasing the time samples spend waiting in the autosampler before HPLC injection. Since this offset is consistent across the fibril titration, the binding values are reported as apparent Kd values.

### Dissolution of tau via HPLC

The same methods were used as the above section, ‘High-performance liquid chromatography’.

### Single Molecule Microfluidic Diffusional Sizing

PDMS microfluidic devices were fabricated using standard soft-photolithography techniques and operated as described previously^38,39^. Sample and buffer were drawn through hydrophilic-treated microchannels at a flow rate of 100 µL h^-1^ by applying negative pressure at the outlet with a Hamilton syringe mounted on a neMESYS syringe pump (Cetoni). Fluorescence was excited using 488 and 647 nm laser lines and detected using the corresponding single-photon avalanche diode (SPAD) detectors. Diffusion profiles were acquired by translating the confocal detection volume across the four innermost channels at the vertical midpoint of the device at 20 µm s^-1^. The resulting fluorescence distributions were fitted by least-squares optimisation to simulated advection-diffusion profiles using previously described software^38^, and hydrodynamic radii were determined from the resulting diffusion coefficients using the Stokes-Einstein relation^40^.

### X-ray crystallography

All crystallization experiments were completed via the sitting drop vapor diffusion method at 20°C in 96-well SwissSci plates. Crystallization plates were set up with a Mosquito LCP from SPT Labtech and monitored using UVEX microscopes and UVEX PS-256 from JAN Scientific. Diffraction-quality crystals for TBa-4 formed in 0.2 M lithium sulfate, 0.1 M sodium acetate, pH 4.5, and 30% (w/v) PEG 8000. Crystals for TBb-1 formed in 0.2 M lithium sulfate, 0.1 M sodium acetate, pH 4.5, and 50% (v/v) PEG 400. Crystals for TBa-5 formed in 0.8 M ammonium sulfate and 0.1 M citric acid, pH 3.5. All crystals appeared in two weeks. Crystals were flash-frozen in liquid nitrogen prior shipping to synchrotron center for diffraction experiment.

Diffraction data was collected either at the Advanced Photon Source on beamline 24-ID-E or National Synchrotron Light Source II on beamline 17-ID-2 (FMX). X-ray intensities and data reduction were evaluated and integrated using XDS^41^ and merged/scaled using Pointless/Aimless in the CCP4 program suite^42^. Structure determination and refinement starting phases were obtained by molecular replacement using Phaser^43^ using the designed model for the structures. Following molecular replacement, the models were improved using phenix.autobuild^44^; efforts were made to reduce model bias by using simulated annealing. Structures were refined in Phenix^44^. Model building was performed using COOT^45^. The final model was evaluated using MolProbity^46^. Data collection and refinement statistics are recorded in Supplementary Table 3. Data deposition, atomic coordinates, and structure factors reported in this paper have been deposited in the Protein Data Bank (PDB), http://www.rcsb.org/.

### Solution NMR spectroscopy

The TBa-3 construct was chosen for solution NMR characterization due to its excellent chemical shift dispersion, long-term stability, and high expression yields in M9 minimal media. Recombinant plasmid DNA (∼100 ng) encoding for TBa-3 was transformed into BL21(DE3) competent *E. coli* cells and colonies were grown on LB-agar plates containing 50 µg/mL kanamycin. A starter culture of fresh bacterial colonies was grown for 18 hours at 37°C at 225 rpm in 60 mL 1×M9 minimal media supplemented with 50 µg/mL kanamycin. To prepare uniformly U-[^15^N,^13^C]-labeled TBa-3, the starter culture was added to 1L 1×M9 minimal media supplemented with 50 µg/mL kanamycin, 1 g ^15^N ammonium chloride (Cambridge Isotope Laboratories #NLM-467), 3 g ^13^C D-glucose (Cambridge Isotope Laboratories #CLM-1396), and 0.2 g ISOGRO-^13^C,^15^N (Sigma-Aldrich #606839). The culture was grown at 37°C at 225 rpm until OD_600_ reached 0.6. Protein expression was induced with 1 mM isopropyl β-d-1-thiogalactopyranoside (IPTG). After induction with IPTG, the culture was grown at 37°C at 225 rpm for 5 hours and then harvested by centrifugation (6,300 rpm, 15 min, 4°C). Purification of apo U-[^15^N,^13^C]-labeled TBa-3 (not bound to PHF6 tau peptide) is described below. Bacterial cell pellet was resuspended with wash buffer (300 mM NaCl, 10 mM imidazole, 50 mM Tris pH 8), lysed by sonication on ice, and the lysate was clarified by centrifugation at 12,000 rpm for 20 min at 4°C. The supernatant was loaded onto a 5 mL HisTrap FF Ni-NTA column (Cytiva # 17525501). The column was then washed with 5 column volumes of wash buffer. TBa-3 protein was eluted using a 0% to 100% linear gradient of elution buffer (300 mM NaCl, 500 mM imidazole, 50 mM Tris pH 8) over 10 column volumes. Fractions containing TBa-3 were pooled and further purified by size-exclusion chromatography on a Superdex 200 Increase 10/300 GL column (Cytiva #28990944) with flow rate of 0.5 mL/min in NMR buffer (100 mM NaCl, 20 mM sodium phosphate pH 6.5, 10% D_2_O). Purified apo U-[^15^N,^13^C]-labeled TBa-3 was concentrated to 300 μL in 3 kDa Amicon Ultra centrifugal filters (Sigma-Aldrich). Protein purity was confirmed by SDS-PAGE. Protein concentration was measured at A_280_ nm by NanoDrop with extinction coefficient from ExPASY ProtParam.

A 2D ^1^H-^15^N amide HSQC spectrum (Bruker pulse sequence hsqcetf3gpsi) was acquired for 580 μM apo U-[^15^N,^13^C]-labeled TBa-3 using standard parameters with recycle delay (d1) of 1.2 sec, ^15^N spectral width of 32 ppm, ^15^N acquisition time of 50 msec, and 4 scans. Peptides for NMR were synthesized at 99% purity (Genscript). Two-fold molar excess of unlabeled PHF6 tau peptide (GGSVQIVYKP) at natural isotopic abundance dissolved in NMR buffer was added to generate the bound state and another 2D ^1^H-^15^N amide HSQC spectrum was acquired with identical acquisition parameters. Backbone resonances (H_N_, N, C_α_, C_β_, CO) of PHF6 tau peptide-bound U-[^15^N,^13^C]-labeled TBa-3 were assigned using standard sequential triple-resonance experiment acquired with non-uniform sampling (NUS) of approximately 20% Poisson-gap sampling schedules. 3D NMR data acquired with NUS was reconstructed with istHMS. The following experiments were recorded: 3D HNCA (Bruker pulse sequence hncagp3d), 3D HNCO (Bruker pulse sequence hncogp3d), 3D HNCACB (Bruker pulse sequence hncacbgp3d), and 3D CBCACONH (Bruker pulse sequence cbcaconhgp3d). Acquisition times were 92 msec in ^1^H, 15 msec in ^15^N, 28 msec in ^13^CO, 13 msec in ^13^C_α_, and 5 msec in ^13^C_β_. Recycle delay was set to 1 sec in all 3D experiments. All solution NMR data were acquired at a ^1^H field of 800 MHz at 25°C on a Bruker AVIIIHD-800 spectrometer equipped with a 3 mm TCI cryoprobe. To obtain through-space restraints for structure calculation, a 3D amide-amide NOESY-HMQC experiment (pulse sequence SOFAST H_N_H_Aro_-NH_N_) was collected with 128 scans, 0.45 sec recycle delay, 300 msec mixing time, ^15^N acquisition time of 15 msec, and ^1^H indirect acquisition time of 18 msec^47^. Nuclear Overhauser effect (NOE) cross-peaks were assigned manually. All data were processed in NMRPipe and analyzed in NMRFAM-SPARKY^48,49^.

Assigned chemical shifts of PHF6 tau peptide-bound U-[^15^N,^13^C]-labeled TBa-3 were input into TALOS-N to calculate secondary structure index (SSI), random coil index order parameters (RCI-S^2^), and dihedral angle restraints toward structure calculation^50^. Despite PHF6 tau peptide being bound in NMR experiments, structure calculations for TBa-3 were performed in the absence of peptide due to lack of NMR-derived information on the orientation of unlabeled PHF6. Structure calculation was performed using the *abrelax* protocol in CS-Rosetta version 3.3^51^. From the 30,000 decoys calculated, the 10 lowest energy models were selected to represent the NMR ensemble. The ensemble was minimized using NOE data restrained molecular dynamics simulations. All-atom molecular simulations in explicit solvent were performed in GROMACS version 2022.4 using the CHARMM36m force field and TIP3P water model. Simulations were set up using the CHARMM-GUI solution builder^52,53^. Trajectories were acquired for 100 nsec (restrained by NOEs) and analyzed in GROMACS. NOE restraints were added to the end of the topology file (topol.top) using the following nomenclature:

[intermolecular_interactions][distance_restraints]; ai aj type index type’ low up1 up2 fac;;

|  |  |  |  |  |  |  |  |  |
|---|---|---|---|---|---|---|---|---|
| 39 | 58 | 1 | 8 | 1 | 0.4 | 0.5 | 0.6 | 1 |
| 86 | 100 | 1 | 9 | 1 | 0.4 | 0.5 | 0.6 | 1 |
| 117 | 141 | 1 | 10 | 1 | 0.4 | 0.5 | 0.6 | 1 |
| 141 | 117 | 1 | 11 | 1 | 0.4 | 0.5 | 0.6 | 1 |
| …. |  |  |  |  |  |  |  |  |

The 10 lowest energy frames were extracted from the trajectory to build the final energy minimized NMR ensemble. Final structures were validated with MolProbity.

### Affinity-purification mass spectrometry and Protein-interaction network analysis

Plate-based AP-MS pull-downs of ALFA-tagged minibinders were carried out in 384-well format, building on the high-throughput interactome workflow established for yeast^54^ and on the ALFA-tag nanobody capture used for human interactome profiling^55^, here adapted to capture designed minibinders from a pooled human cell lysate. 384-well Pierce Streptavidin High Binding Capacity plates (Thermo Scientific, 15504) were coated with 125 ng biotinylated anti-ALFA nanobody in 50 µl wash buffer (50 mM Tris-HCl pH 7.5, 150 mM NaCl, 5% glycerol) for 2.5 h at room temperature and 1,200 rpm, washed twice, blocked with excess D-biotin in a single step, washed again and stored at 4°C. A pooled human cell lysate (HeLa, Jurkat, HepG2, MCF7, A549, HEK293F, HEK293T, Raji, Nalm-6, EA.hy926, MDA-MB-231 and HEK-Blue IL-2) was prepared in lysis buffer (25 mM Tris-HCl pH 7.5, 150 mM NaCl, 1% NP-40, 5% glycerol) freshly supplemented with EDTA-free cOmplete protease inhibitor, 2 mM MgCl2 and 1:1000 benzonase, cleared (16,000 × g, 20 min, 4°C) and adjusted to 2.5 mg/ml. Recombinant MAPT (Tau-441, human recombinant, biotin labeled; AnaSpec; Cat. No. AS-56084) was spiked into the lysate at low nanomolar concentrations, corresponding to the abundance range of low to medium abundant endogenous proteins. The spiked lysate was dispensed into the nanobody-coated plates at 50 µl per well, and the minibinders were added to their corresponding wells to a final concentration of 500 nM. Plates were sealed and incubated for 3 h at 4°C and 1,400 rpm. Plates were then washed twice with lysis buffer lacking protease inhibitor, MgCl_2_ and benzonase, and twice with the same buffer without detergent (1 min, 1,400 rpm each). Bound proteins were digested on-plate with 20 µl of 6 M urea in 10 mM Tris-HCl pH 8.5 containing 3 mM DTT and LysC (12 h, 30°C, 1,500 rpm), followed by 40 µl of 10 mM Tris-HCl pH 8.5 containing 7.5 mM 2-chloroacetamide and trypsin (3.5 h, 30°C, 1,200 rpm). Digests were acidified to 1% TFA and 15 µl was loaded onto Evotips. Peptides were separated on an Evosep One using an 11.5 min gradient (Whisper 120 samples per day) on an IonOpticks column and analysed on an Orbitrap Astral with FAIMS (compensation voltage -40 V, spray voltage 1,900 V) in data-independent acquisition mode, with MS1 at 120,000 resolution over 380 to 980 m/z followed by 100 variable isolation windows at 10 ms injection time. Raw files were processed with DIA-NN 2.2.0 at 1% FDR, with 10 ppm MS2 and 6 ppm MS1 mass accuracy, match-between-runs, relaxed protein inference and RT profiling enabled, against an in silico predicted spectral library generated from the reviewed human UniProt proteome (UP000005640) supplemented with the minibinder sequences (tryptic specificity, one missed cleavage, peptide length 7 to 30 residues, fixed carbamidomethylation of cysteine).

For each of the five tau binder screens, raw protein-enrichment results were filtered to retain hits with log2_fold_change > 1 and adjusted_P_value < 0.05. The retained proteins were queried against a predicted human protein-protein interaction network^56^ using an estimated precision of 0.6, with tau protein represented as MAPT (UniProt P10636). Proteins with a direct interaction with MAPT were annotated as direct tau partners, whereas proteins interacting with at least one direct tau partner were annotated as indirect tau partners. Proteins with structural surfaces similar to tau were identified using ProBiS^57^ and annotated when the ProBiS Z-score was >3. Tau homologs were identified from MMseqs2^58^ sequence-similarity results. Where a protein met more than one criterion, annotations were assigned in the following order: direct partner, similar surface, homolog, and indirect partner. These hits are subsequently labelled in the figure.

### FRET-based tau aggregation assay in a tau-expressing reporter cell line

A Halo tag was cloned downstream from PHF6/PHF6* binders using In-Fusion Cloning Kit (Takara) into a pcDNA3.1 plasmid backbone with a CMV promoter (Invitrogen) and modified with a selectable marker.

HEK293T tau biosensor cells were purchased from ATCC and cultured in DMEM with 10% FBS, 0.2% penicillin-streptomycin at 37°C with 5% carbon dioxide^59^. For flow experiments, cells were plated at a density of 75k cells/well in a 24 well plate. 24 hours after plating, 500 ng of plasmid which express tau binders was transfected with Lipofectamine 3000. 24 hours after transfection, seeding with clarified tau brain homogenate from Tg2541 tau transgenic animals at a final concentration of 0.5 ng/uL was performed as previously described^60^. TMRDirect Halo ligand (200 nM) was added at the time of seeding to label Halo-tagged proteins. Cells were then processed for flow cytometry 24 hours after Halo labeling.

Flow cytometry was performed as previously reported^60^. In brief, cells were trypsinized, washed with PBS, and passed through 40 μm sterile filters. Then, flow cytometry was done with a BD FACSCelesta™ Cell Analyzer using filter sets 405-450 (CFP), 405-525 (FRET), and 561-585 (TMRDirect). Analysis was performed using FlowJo, and control samples were set to a false FRET percentage of 1 as previously reported^60^. The integrated FRET density is calculated as the percent of FRET-positive cells multiplied by the median FRET intensity within the FRET positive population.

For flow cytometry analysis of Halo constructs, samples were prepared for flow cytometry as described above with the addition of the filter set 561-585 for Halo expression. Gating for the Halo-expressing cells was performed following gating for single cells, and prior to gating for FRET positivity.

### DAmFRET analysis of binder activity against seeded tau amyloid formation

Co-transfections were performed as previously reported, with modifications for using two plasmids^61^. Briefly, HEK293T cells were plated in 96-well plates at 5 x 105 cells per well in 130 µL of medium 18 to 24 h before transfection. HEK293T cells were co-transfected with 1) a plasmid expressing via the EF-1α promoter the amyloid-forming protein of interest fused to a rigid linker 4x(EAAAR) and mEos3.2 (rhm0965: tau 2N4R(S320F)-mEos3.2, rhm1129: tau 2N4R(246-378 S320F)-mEos3.2, rhm0511: mEos3.2-TDP43(274-414), or rhm1055: α-synuclein (A53T)-mEos3.2); 2) a plasmid expressing via the doxycycline inducible “tight Tet-responsive element (TRE)” promoter the tau binder followed by two copies of the co-translational ribosome skipping sequence (P2A) and the fluorescent protein BDFP1.6:1.6 (rhm1267: TBa-1, rhm1268: TBa-2, rhm0964: TBa-3, rhm1271: TBa-4, rhm1272: TBa-5, rhm1269: TBb-1, rhm1265: TBb-2, or rhm1266: TBb-3) or BDFP1.6:1.6 alone as a negative control (rhm0731); and 3) sonicated tau pre-formed fibrils (PFFs). All plasmids and sequences are available upon request. PFFs were sonicated to fragment them and increase seeding capacity.

Plasmids and fibrils were combined in a single Lipofectamine 3000 reaction so that all components were delivered to the same cells. Briefly, HEK293T cells were plated in 96-well plates at 5 x 10^5^ cells per well in 130 µL of medium 18 to 24 h before transfection. Tau P301S 2N4R fibrils (StressMarq) and αSyn Type 2 fibrils (StressMarq) were diluted twofold to 1 mg/mL and sonicated in a Diagenode Bioruptor Pico water bath sonicator for two cycles of 30 s on and 30 s off. TDP in vitro assembled fibrils were sonicated at the storage concentration (0.2µg/µL) using the same settings. Transfections were assembled in triplicate. The DNA mix consisted of 0.36 µg total plasmid, with each plasmid in a co-transfection accounting for 0.18ug of the total. 0.9 µg of sonicated fibrils was added to treated mixtures, then 0.72µL P3000, and Opti-MEM for a final volume of 36 µL. Then, Lipofectamine 3000 was diluted in OptiMEM at a ratio of 0.75 µL Lipofectamine 3000 per 9.25 µL Opti-MEM. This mixture was held at room temperature for 5 min, added to the DNA mix in equal volume, and incubated for a further 20 min. Finally, 20 µL was added per well, giving 0.10 µg of DNA, 0.25 µg fibrils, 0.2 µL P3000, and 0.75 µL Lipofectamine 3000 per well.

48 hours after transfection, cells were fixed, photoconverted, and analysed by flow cytometry. Cells were detached with 50 µL of TrypLE Express for 5 min at room temperature and collected in a 96-well round bottom plate (Corning). A 50 µL PBS wash was added to the original plate and pooled with the collected cells. Cells were fixed by adding 100 µL of 4% paraformaldehyde for 10 min at room temperature, then pelleted at 500 ×g for 5 min. The supernatant was discarded and the pellet was resuspended in 110 µL of PBS containing 10 mM EDTA. Photoconversion time with a 405 nm lamp was empirically optimized to provide the best ratio of donor to acceptor with the clearest FRET signal. DAmFRET acquisition was conducted in accordance with previous studies^61^. The x-axis on each plot is Acceptor intensity, which is a proxy for concentration in the cells. The y-axis is ratiometric FRET, or AmFRET, calculated as FRET/Acceptor. This results in a linear measurement of FRET intensity for each cell. Cells lacking assembly showed diffuse monomer and AmFRET near zero, whereas cells containing assemblies formed a discrete high-FRET population. In seeded conditions this population appeared at lower acceptor intensity than in unseeded conditions, reflecting the lower monomer concentration required for seed-templated growth than for a reaction relying on nucleation.

### Western blot analysis for dissolution

Tau aggregates (5 µM monomer equivalents) were incubated with binders at 0.625, 1.25, 2.5 or 5 µM in H2 buffer in a final volume of 8 µL, in protein LoBind tubes, for 22 h at 37°C with shaking at 1,000 rpm. Aggregate-only reactions were included as controls. Samples were separated into solution and aggregated fractions by centrifugation at 20,000 × g for 30 min at 4°C; 6 µL of supernatant was removed without disturbing the pellet and mixed with 1.5 µL 5x sample buffer, and the pellet was resuspended in 6 µL 5x sample buffer. All samples were vortexed, briefly centrifuged and heated at 95°C for 5 min.

Samples were resolved on (4–20%) gradient polyacrylamide gels at 120 V and transferred to PVDF membranes using a Trans-Blot Turbo system (Bio-Rad, Mixed MW program). Membranes were blocked in 5% nonfat milk in TBST and probed overnight at 4°C with the pan-tau monoclonal antibody Tau (A-10) (Santa Cruz, sc-390476; 1:3,000 in 5% BSA/TBST), washed three times for 5 min in TBST, and incubated for 1 h at room temperature with IRDye 800CW goat anti-mouse IgG (LI-COR; 1:20,000 in 5% BSA/TBST). Membranes were imaged on a LI-COR Odyssey M. Band intensities were quantified in Empiria with Adaptive Background Subtraction, and the fraction of tau in solution versus combined supernatant and pellet fraction was calculated for each condition.

See section ‘Western blot analysis for LNP delivery’ for tau:phosphorylated tau ratio details.

### NS-EM grid preparation

Samples for NS-EM were dropped onto freshly glow-discharged carbon-coated copper grids and incubated for 1 min, and excess sample was removed by blotting on filter paper. The grids were then stained with 2% (w/v) uranyl acetate for 1.5 min, and excess uranyl acetate was blotted off. Finally, the grids were examined using a Tecnai Spirit transmission electron microscope (FEI) at an acceleration voltage of 120 kV.

### CCK-8 Assay

A CCK-8 Cell Viability Kit was purchased from Dojindo. Cells were seeded at 2x10^4^ cells per well in a 96-well plate. After 24 hours of stabilization, media was changed with binder or BSA treatment (100 uL media + protein of interest). At t=22 hours, SDS treatment was added. At t=24 hours of incubation, CCK-8 (10 μL) was added and incubated for 4 hours. Cell viability was measured via absorbance at 450 nm.

### Preparation and characterization of mRNA-LNPs

In vitro transcribed (IVT) mRNA encoding TBa-2 (total length, 510 nt) containing a 5′ Cap 1 structure, 100% N^1^-methylpseudouridine substitution, and a 100-nt poly(A) tail was custom-synthesized by GenScript and supplied in 1 mM sodium citrate buffer (pH 6.5; integrity 98.3% by capillary electrophoresis, endotoxin <10 EU/mg). SM-102^62,63^ (CAS No. 2089251-47-6), DSPC (CAS No. 816-94-4), cholesterol (CAS No. 57-88-5), and DMG-PEG2000 (CAS No. 160743-62-4) were purchased from Avanti Polar Lipids. SM-102-based lipid nanoparticles encapsulating TBa-2 mRNA (mRNA-LNPs) were formulated via microfluidic mixing using an automated nanoparticle synthesis system (Sunshine, Unchained Labs) equipped with a 490 trident T-chip. To prepare the organic phase, these lipids were dissolved in ethanol at a molar ratio of 50:10:38.5:1.5 (total lipid concentration of 2 mg/mL) and rapidly mixed with an aqueous phase containing TBa-2 mRNA in 10 mM citrate buffer (pH 4.0) at a final N/P ratio of 6, defined as the molar ratio of amine groups in the ionizable lipid to phosphate groups in the mRNA. Mixing was performed at an aqueous-to-organic flow rate ratio of 3:1 and a total flow rate of 8 mL/min. Following formulation, ethanol removal and buffer exchange into 1× PBS were performed by ultrafiltration using an Amicon Ultra-2 centrifugal filter unit (100 kDa MWCO, MilliporeSigma). The hydrodynamic diameter and polydispersity index (PDI) of the purified mRNA-LNPs were measured by dynamic light scattering (DLS) using a Zetasizer Pro (Malvern Panalytical). mRNA encapsulation efficiency was determined using the Quant-iT RiboGreen RNA reagent (Invitrogen, cat# R11490) according to the manufacturer’s instructions.

### mRNA-LNP treatment

QBI-293 (HEK293-derived) cells stably expressing full-length human tau (2N4R) carrying the P301L mutation with a GFP tag (T40/P301L-GFP) under a doxycycline (Dox)-inducible promoter were cultured for this experiment. The clone was established by transducing Myc-K18/P301L tau fibrils and sorting for aggregate-bearing cells, as described previously^36^. The cells were maintained in DMEM (Gibco, cat# 11995) supplemented with 10% FBS (Welgene, cat# S001-01), 1× penicillin–streptomycin–glutamine (Gibco, cat# 10378016), 5 μg/mL blasticidin (InvivoGen, cat# ant-bl-05), 200 μg/mL Zeocin (InvivoGen, cat# ant-zn-1), and 100 ng/mL Dox (Sigma-Aldrich, cat# D5207) at 37°C in a humidified atmosphere containing 5% CO_2_.

QBI-293 cells were seeded in 6-well plates at a density of 2 × 10^5^ cells per well and allowed to stabilize for 24 h. The medium was then aspirated, and the cells were washed with DPBS. Fresh complete medium containing 100 ng/mL Dox was added, and the cells were treated with 2 μg of TBa-2 mRNA encapsulated in LNPs. PBS was used as a vehicle control at a volume equal to that of the LNP treatment. After 72 h of incubation, the medium was aspirated, and the cells were washed twice with DPBS. Then, 200 μL of RIPA buffer supplemented with 1% (v/v) Protease and Phosphatase Inhibitor Cocktail (Sigma-Aldrich, cat# PPC1010) was added to each well, and the plate was incubated on ice for 15 min. The cells were scraped and transferred to low-binding 1.5 mL microcentrifuge tubes, vortexed vigorously for 30 s, and incubated on ice for an additional 15 min. The lysates were centrifuged at 14,000 × g for 15 min at 4°C, and the supernatants were collected and stored at −80°C until use.

### Western blot analysis for LNP delivery

Protein concentrations were determined using a BCA assay. Samples were mixed with 5× loading dye containing 10% β-mercaptoethanol and denatured at 90°C for 7 min. Then, 2 μg of total protein per lane from the same lysates was loaded on two separate hand-cast 1.0-mm SDS-polyacrylamide gels (10% resolving gel and 4% stacking gel) in Novex Tris-Glycine SDS running buffer (Thermo Fisher Scientific). Electrophoresis was run at 60 V for 30 min through the stacking gel, followed by 120 V for approximately 80 min. Proteins were transferred to PVDF membranes by wet transfer at 90 V for 90 min in transfer buffer containing 20% methanol under cold conditions. Transfer efficiency was confirmed by Ponceau S staining. The membranes were blocked with 3% BSA in 1× TBST for 1 h at room temperature. After blocking, each membrane was cut according to molecular weight into a tau-containing portion and a GAPDH-containing portion. The tau portions were incubated overnight at 4°C with Tau5 (BioLegend, cat# 806401; 1:20,000) or AT8 (Thermo Fisher Scientific, cat# MN1020; 1:20,000) on the two separate membranes, and the GAPDH portions of both membranes were incubated with GAPDH antibody (BioLegend, cat# 649202; 1:2,000). All antibodies were diluted in 3% BSA in 1× TBST. After three 15-min washes with cold 1× TBST, the membranes were incubated for 3 h at 4°C with HRP-conjugated goat anti-mouse IgG (BioLegend, cat# 405306) diluted 1:3,000 in 3% BSA in 1× TBST. The membranes were washed three more times (15 min each) with cold 1× TBST. Signals were developed using ECL reagent (BioLegend, cat# 426316) and imaged using a ChemiDoc imaging system (Bio-Rad).

Band intensities were quantified in Fiji (ImageJ 2.16.0/1.54p) with the Band/Peak Quantification Tool plugin (Ohgane & Yoshioka, dx.doi.org/10.17504/protocols.io.7vghn3w), selecting each band with a rectangular ROI and subtracting a local background estimated as the median intensity of a 3-pixel border around the ROI. Each target intensity was divided by the GAPDH intensity of the same lane and membrane, and expressed relative to the mean of the PBS group, set to 100%; AT8 was normalized to GAPDH only, not to total tau. Significance was assessed by unpaired, two-tailed Welch’s t-test against PBS, without correction for multiple comparisons. The same trend was observed in an independent earlier experiment (Extended Data Fig. 7).

### Generation of stable cell lines expressing Fbox11-binder fusion proteins

Fusion constructs consisted of the N-terminal Fbox11 fragment (F-W11; residues 33–228 of human FBXO11, UniProt Q9UKB1) followed by a GGSGGSGGGG linker and the binder sequence at the C terminus. The F-W11 sequence used was:

MCALSCLQSMPSVRCLQISNGTSSVIVSRKRPSEGNYQKEKDLCIKYFDQWSESDQVEFVEHLISRMCHYQHGHINSYLKPMLQRDFITALPEQGLDHIAENILSYLDARSLCAAELVCKEWQRVISEGMLWKKLIERMVRTDPLWKGLSERRGWDQYLFKNRPTDGPPNSFYRSLYPKIIQDIETIESNWRCGRH

followed in each construct by the linker GGSGGSGGGG and the binder sequence (Supplementary Table 1). All constructs were codon-optimised and cloned into pcDNA3.1.

To generate stable transfectant cell lines, HEK/tau cells were seeded and transfected with the pcDNA3.1 plasmids encoding the FBXO11–binder fusions using Lipofectamine 2000. Forty-eight hours after transfection, G418 was added at 200 μg/mL. Individual clones were isolated by limiting dilution and expanded. Expression of the fusion proteins was confirmed by western blot, and stable cell lines were maintained in medium containing 100 μg/mL Zeocin and 100 μg/mL G418.

### Western blot analysis of Fbox11-binder fusion proteins

Stable HEK293/tau cell lines were harvested in 1x PBS, transferred to Eppendorf tubes, weighed and snapped frozen in liquid nitrogen. Cells were subsequently resuspended in 5 uL of RAB buffer per 1 mg of cell pellet supplemented with protease inhibitor cocktail (ROCHE). Lysates were brought to 1x in SDS-PAGE sample buffer with DTT and denatured by boiling for 5 minutes. Samples were cleared by centrifugation at 12k x g for 10 min. Proteins were separated by SDS-PAGE on a 4-15% Criterion precast gel (BioRad) then transferred to PVDF membrane using the Criterion transfer system. Membranes were blocked for 1 hr at room temperature in 5% non-fat milk in 1x PBS then incubated overnight at 4°C with primary antibodies against rabbit anti-tau polyclonal antibody (DAKO Catalog A0024), 1:500K and mouse anti-actin (Sigma Catalog A4700), 1:100K. Membranes were washed 5 x in 1x PBS then incubated with HRP-conjugated secondary antibodies (Jackson Immuno goat-anti mouse) for 1 hr at room temperature, then washed 3x in TBST before visualization by chemiluminescence using Clarity ECL substrate (BioRad) and exposed to autoradiography film for 10s to 10 min in a darkroom. Films were developed using an automated AFP Mini-Medical Series film developer.

## Data availability

Atomic coordinates have been deposited in the Protein Data Bank (http://www.rcsb.org/). The backbone chemical shift assignments of TBa-3 were deposited to the Biological Magnetic Resonance Bank with accession code 31311.

## Acknowledgements

Caixuan Liu and Hannah L. Han contributed equally to this work and are designated co-first authors. Either author may list their name first when referring to this work in a curriculum vitae, grant application or presentation.

We would like to thank the Institute for Protein Design and the Baker lab for general discussion. In particular, Yang Hsia and Magnus Bauer for guidance on experimental validation, William Guhr for experimental assistance, Madison Kennedy for manuscript writing and editing, and Justin English for project coordination. A special thanks to Sofia Lövestam and Sjors Scheres for guidance and initial disaggregation findings.

This research was supported by the National Research Foundation of Korea (NRF) grant funded by the Korea government (MSIT) (RS-2025-00558381 and RS-2025-14383304) (G.L), Samsung Research Funding & Incubation Center of Samsung Electronics under Project Number SRFC-MA2502-07 (G.L), the National Institute of General Medical Sciences (NIGMS; R35GM160468 to Q.C.) and the Welch Foundation (I-2270-20260402 to Q.C.), a studentship from the Wilkinson Foundation (Y.Z.), a postdoctoral fellowship from American Cancer Society (PF-24-1318557-01-TBE to S.K.), a studentship from Novo Nordisk (H.L.H), the Madison and Lila Self Graduate Fellowship at the University of Kansas (L.E.B.), and the Stowers Institute for Medical Research (R.H.). Andrew C. McShan acknowledges funding from the National Science Foundation through CAREER Award #2442018. Andre C. Michaelis, L.G. and M.M. were supported by the Max Planck Society for the Advancement of Science.

This work is based upon research conducted at the Northeastern Collaborative Access Team beamlines, which are funded by the National Institute of General Medical Sciences from the National Institutes of Health (P30 GM124165). The Eiger 16M detector on the 24-ID-E beam line is funded by a NIH-ORIP HEI grant (S10OD021527). This research used beamtime awards (DOI: https://doi.org/10.46936/APS-193772/60016687) from the Advanced Photon Source, a U.S. Department of Energy (DOE) Office of Science User Facility operated for the DOE Office of Science by Argonne National Laboratory under Contract No. DE-AC02-06CH11357. This research used resource 17-ID-2 (FMX) beamline of the National Synchrotron Light Source II, a U.S. Department of Energy (DOE) Office of Science User Facility operated for the DOE Office of Science by Brookhaven National Laboratory under Contract No. DE-SC0012704. The Center for Bio-Molecular Structure (CBMS) is primarily supported by the NIH-NIGMS through a Center Core P30 Grant (P30GM133893), and by the DOE Office of Biological and Environmental Research (KP1607011). NSLS-II is a U.S. DOE Office of Science User Facility operated under Contract No. DE-SC0012704. This publication resulted from data collected using beamtime obtained through NECAT BAG proposal #317877.

## Contributions

D.B. directed the work. C.L., H.L.H., and D.B. designed the research, led the project throughout, and wrote the manuscript with input from all authors. G.R.L., T.P.J.K., B.C.K, and D.B. supervised research. C.L. designed the binders TBa-2, TBb-2, TBb-3, TBa-1, and TBb-1. H.L.H. designed binders TBa-4 and TBa-5 under supervision of G.R.L., H.L.H. and D.D.S. revised the hallucination-based design method and H.L.H. designed binder TBa-3 with supervision from D.D.S.. C.L. and H.L.H conducted the screening of the binders and did all-by-all specificity BLI. M.K.S. and Andrew C. McShan performed NMR experiments. C.L., S.G., A.M., P.H. and G.S.R. prepared samples for crystallography. A.K.B., A.K., J.M. and H.N. obtained all the crystal structures. H.L.H., E.A., Y.Z., L.O.P., E.A.A.,T.A., A.G.D., and M.O.A. performed the in vitro ThT-based tau fibril growth inhibition assays, the fibril-binding assays and dissolution assay under the supervision of T.P.J.K. and S.L.. J.W., H.L.H and Y.Z. did the kinetic analysis with inputs from E.A. and G.M.. C.L., H.L.H. and G.R.L. conducted the yeast surface display, with N.R. conducting NGS sequencing, H.L.H. G.R.L., and C.L. analyzed the NGS results. C.L. validated binder–target colocalization in HeLa cells. C.L. and H.L.H. performed the circular dichroism experiments. X.L. M.L. and C.M. synthesized the biotin-labelled peptides. L.E.B., S.S. and J.J. performed the DAmFRET assay and analyses with the supervision of R.H.. S.A. performed the tau fibril disassembly assays and the western blots. C.L. performed the negative-stain electron microscopy. V.L.N. and M.V.A. performed the cell-based tau FRET biosensor seeding assays with HaloTag-fused binders under supervision of R.P.. M.B. performed the cell-based tau degradation assays under supervision of B.C.K. and S.K.. Andre C. Michaelis designed and performed the AP-MS experiments. Andre C. Michaelis and L.G. performed AP-MS experiments including the plate-based pull-downs of the ALFA-tagged minibinders and LC-MS measurements under supervision of M.M.. R.Y. analyzed protein-interaction network in AP-MS with the supervision of Q.C. E.H. and N.M-B. cloned, expressed and purified the alfa-tagged tau binders. G.A. provided ideas and guidance on the IP/MS specificity analysis. J.B. performed the mRNA–LNP delivery and cell viability experiments under the supervision of D.L.

## Ethics Declaration

Caixuan Liu, Hannah L. Han, Gyu Rie Lee, and David Baker are inventors on a PCT patent application submitted by the University of Washington for the design, composition and function of the proteins targeting tau.

Hannah L. Han, Danny D. Sahtoe, and David Baker are inventors on a PCT patent application submitted by the University of Washington for the design, composition and function of designed binder TBa-3 (2HLT11).

## Extended Data Figures

**Extended Data Fig. 1.**
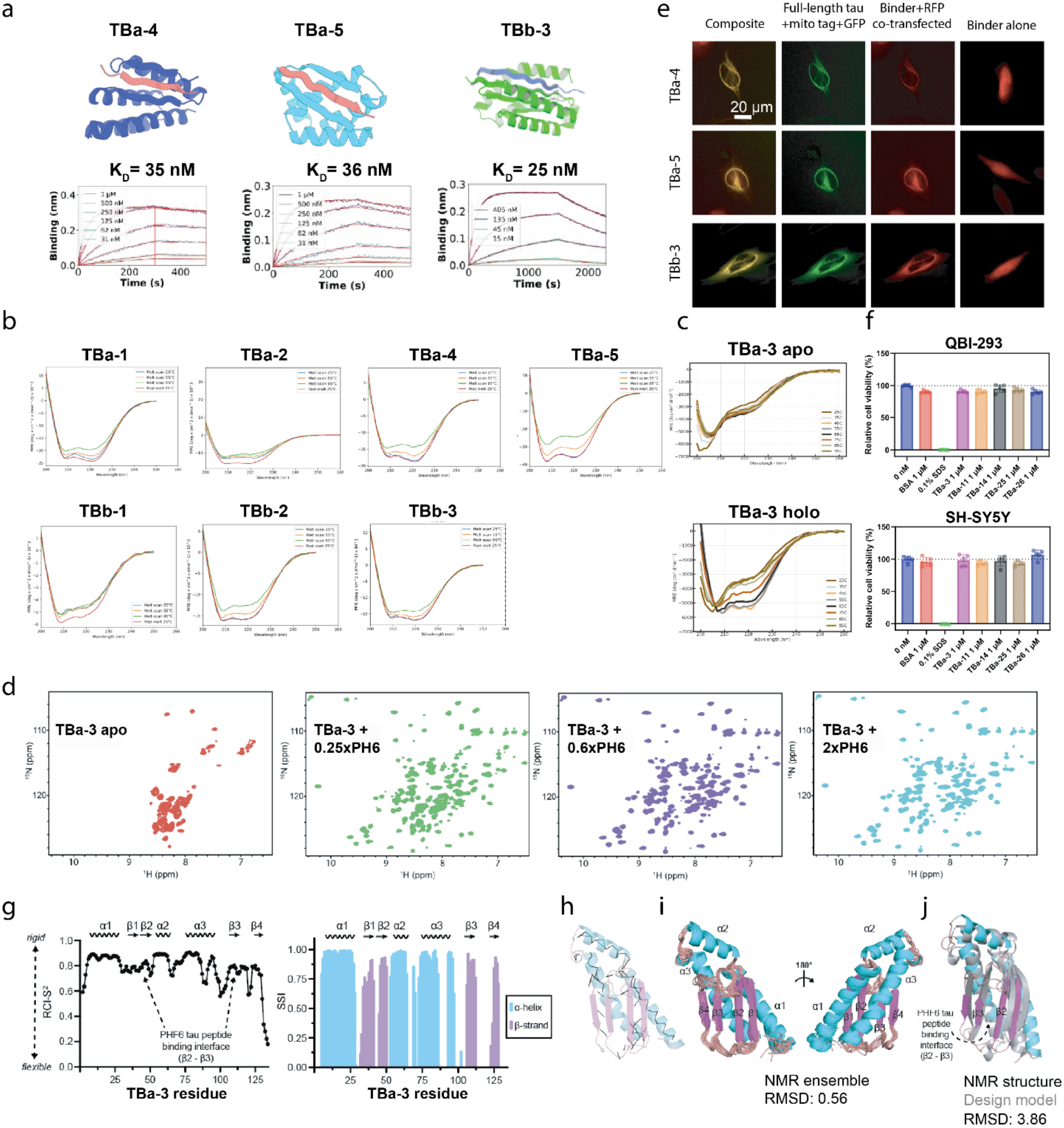
Biophysical characterization of tau binder designs. **a**, Computational design models and BLI measurements of designed binders. **b**, Circular dichroism data show that the tau binders have helical secondary structure and are stable up to 95°C. **c**, Circular dichroism of TBa-3 apo and holo structures indicating conformational change. **d**, Representative 2D ^1^H-^15^N amide HSQC spectra of ^15^N-labeled 1.67 mM TBa-3 in the apo state (red), in the presence of 0.2-fold molar ratio of PHF6 peptide (blue), in the presence of 0.6-fold molar ratio of PHF6 peptide (purple), and in the presence of 2-fold molar excess PHF6 peptide (cyan). Spectra were acquired at a ^1^H field of 800 MHz at 25°C. The PHF6 peptide sequence is GGSVQIVYKP. **e**, Colocalization of designed binders with the full-length target in HeLa cells. **f**, CCK-8 cell viability assay on QBI-293 (top) or SH-SY5Y cells (bottom). **g**, TALOS-N derived RCI-S 2 (higher and lower values indicate rigid and flexible residues, respectively) and SSI (cyan=α-helix, purple=β-strand) of PHF6 bound TBa-3. **h**, NMR-derived through-space amide-amide NOE contacts (dotted black lines) plotted into the NMR structure of PHF6-bound TBa-3. **i**, Ensemble of 10 lowest energy NMR structures of PHF6-bound TBa -3. **j**, Overlay of the lowest energy NMR structure of TBa-3 versus the design model. The bound PHF6 peptide is not shown because its conformation could not be modeled due to lack of NMR-derived information.

**Extended Data Fig. 2.**
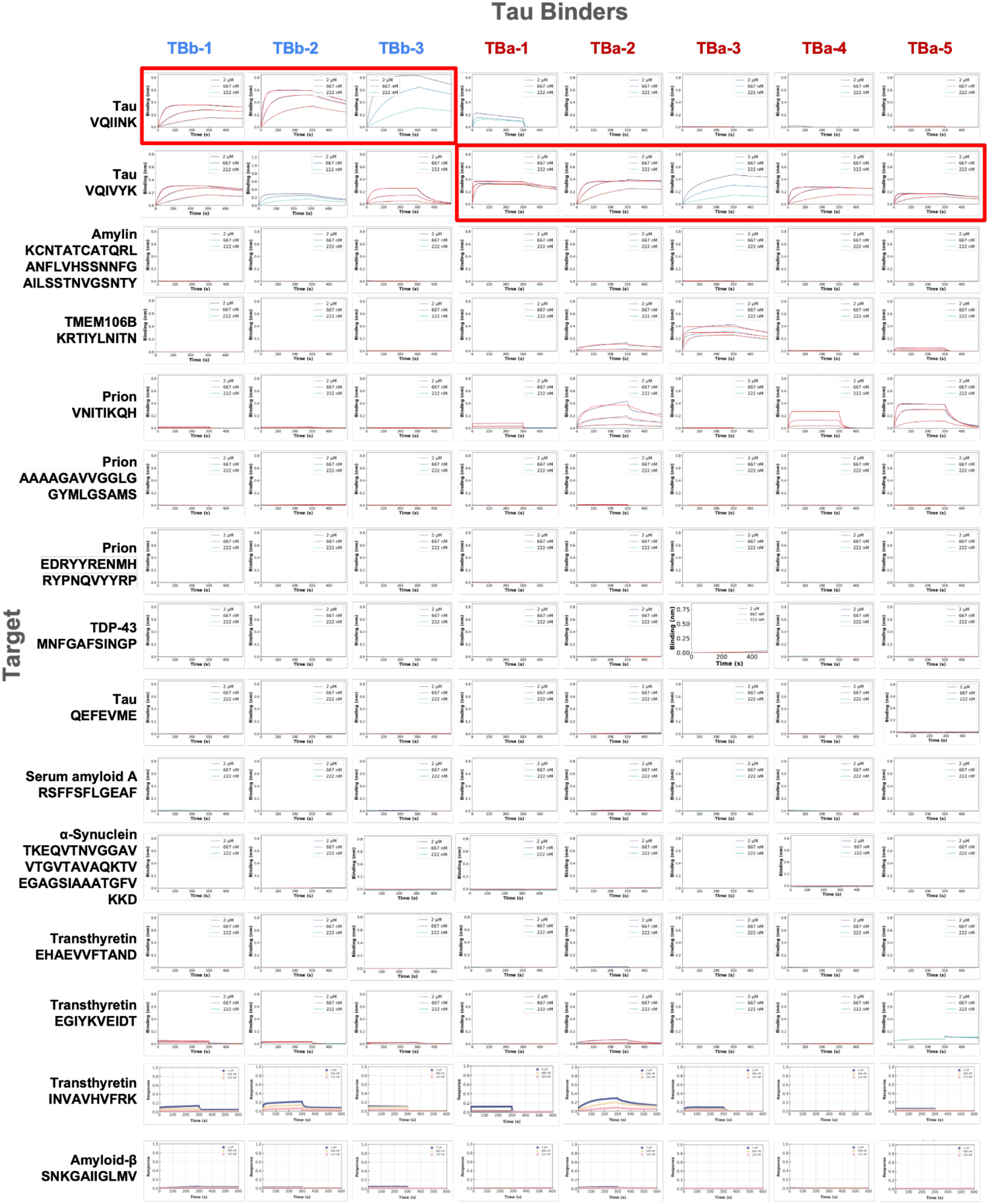
All-by-all specificity screen of designed tau binders via biolayer interferometry. Binding of eight designed binders (columns) against 15 amyloidogenic and disordered peptide targets (rows). Each panel shows BLI traces recorded at three binder concentrations (2 μM, 667 nM and 222 nM). Biotinylated target peptides were immobilized on streptavidin biosensors to equal signal. Red boxes indicate the target for each binder family. VQIINK for PHF6*-targeting binders (TBb-1-3) and VQIVYK for PHF6-targeting binders (TBa-1-5). Binders bound their intended motif and showed little or no response to the majority of off-target sequences.

**Extended Data Fig. 3.**
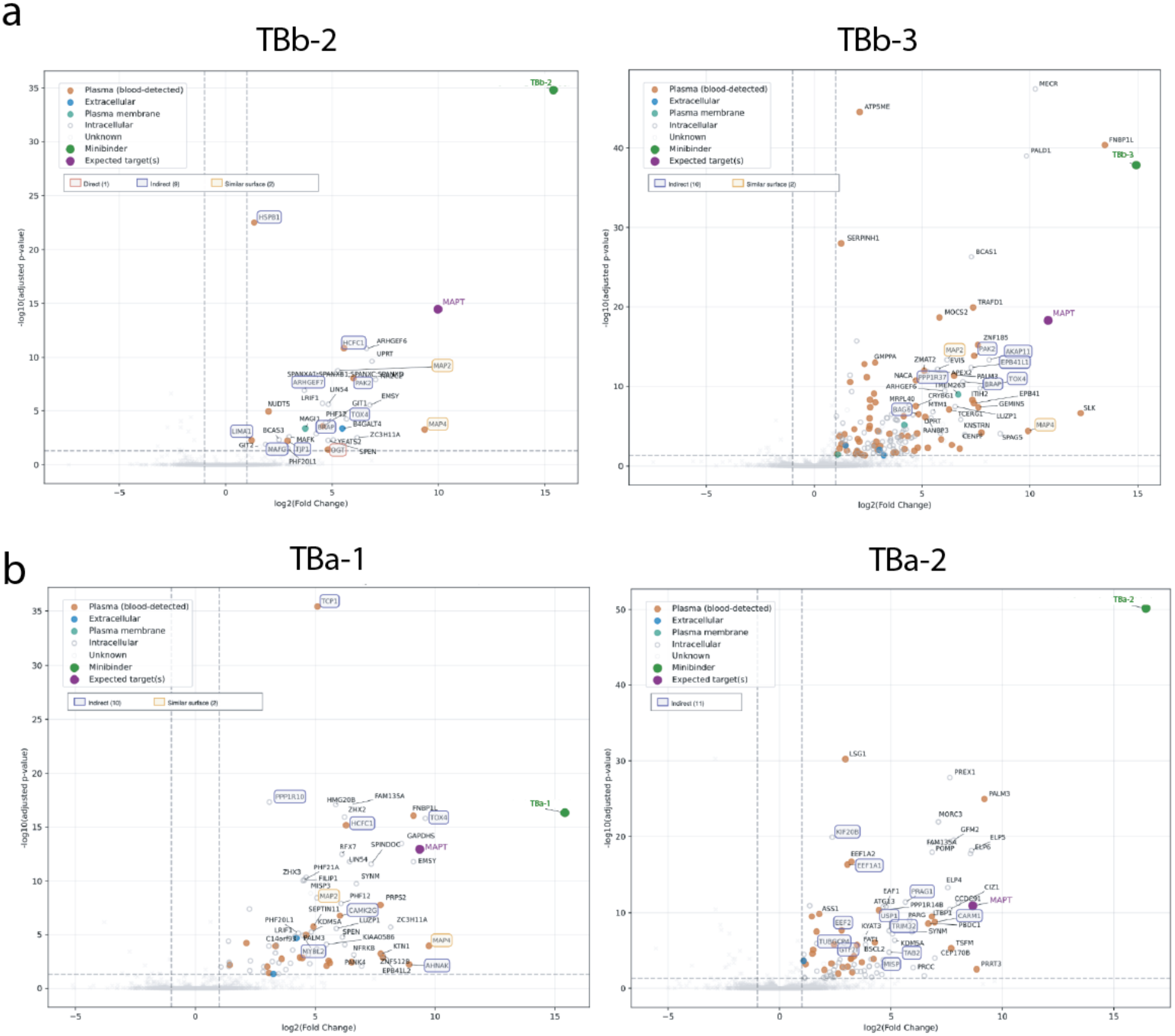
AP-MS of tau binders. **a**,**b**, Volcano plots of protein enrichment (log2fold change) against significance (-log10 adjusted p-value) for pulldowns with PHF6*-targeting binders (**a**) and PHF6-targeting binders (**b**), relative to a combined reference set of lysate-only controls and more than 100 parallel pulldowns using binders against unrelated targets. Recombinant tau (MAPT, purple) was spiked into pooled human cell lysate at low nanomolar concentration and was significantly enriched by all five binders. The binder is shown in green. Remaining proteins are colored by annotated subcellular localization. Boxed labels denote hits classified by protein-interaction network analysis as direct tau partners (red outline), indirect partners interacting with at least one direct tau partner (purple outline) or as proteins with surfaces structurally similar to tau identified by ProBiS with a Z-score > 3 (orange outline). The number of proteins in each category is indicated in the panel legend. Dashed lines indicate the fold-change and significance cut-offs.

**Extended Data Fig. 4.**
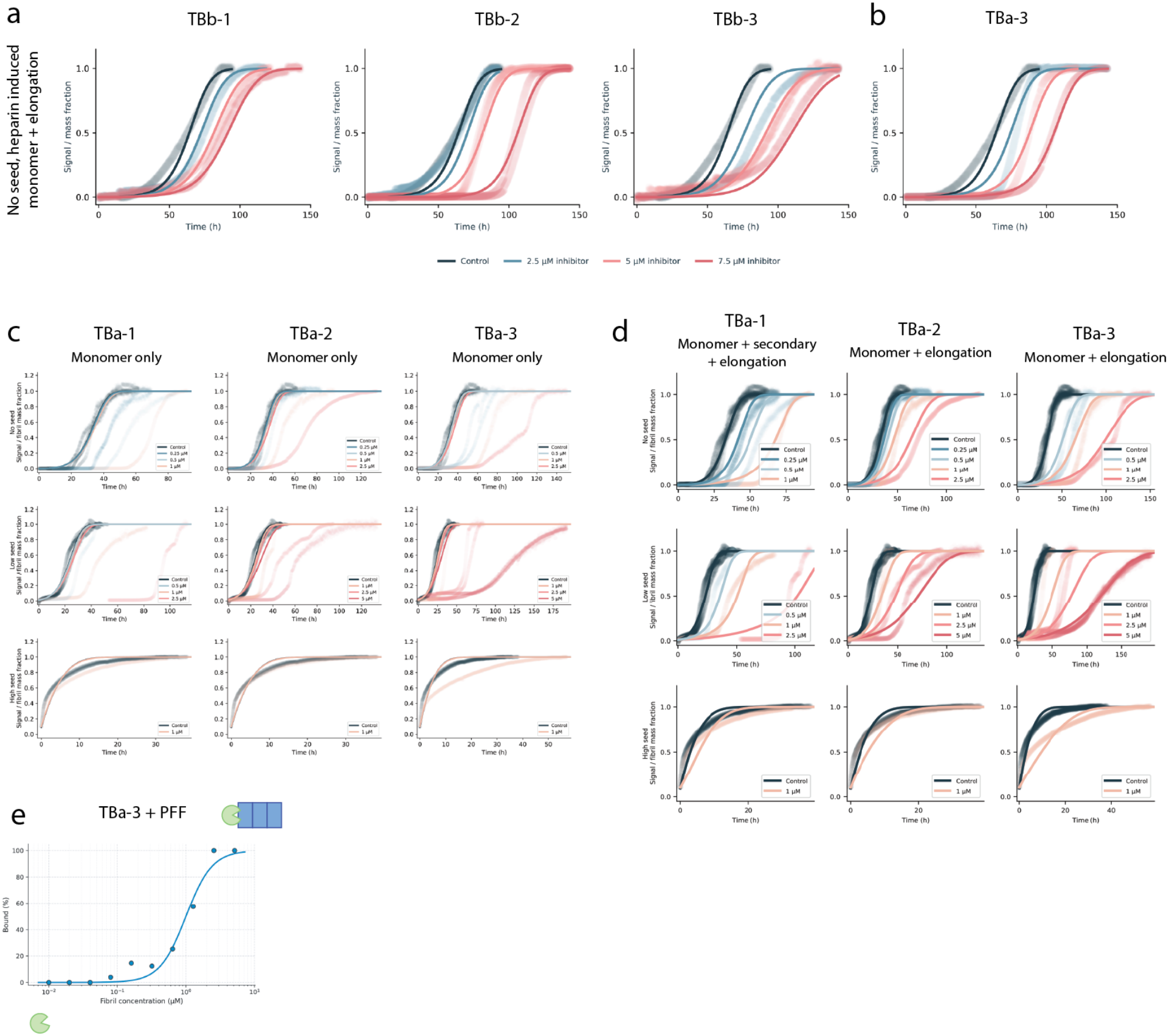
Additional kinetic data from ThT aggregation assays. **a**, Kinetic traces for PHF6*-targeting binders (TBb-1, TBb-2 and TBb-3) in the heparin-induced 2N4R tau (10 μM) aggregation model at binder concentrations of 2.5-7.5 μM. **b**, TBa-3 (PHF6) in the same heparin-induced 2N4R model with global kinetic fitting to the same monomer binding and elongation inhibition mode as seen in the tau304-380(C322S) kinetic analysis in panel d. **c**, Kinetic misfit of binders TBa-1, TBa-2, and TBa-3 to a monomer (10 μM) inhibition only model. **d**, Global kinetic analysis and proposed mechanisms of TBa-1, TBa-2 and TBa-3 against aggregation-prone tau304-380(C322S). **e**, Microfluidic diffusional sizing (MDS) of TBa-3 binding to tau304-380(C322S) preformed fibrils (PFFs).

**Extended Data Fig. 5.**
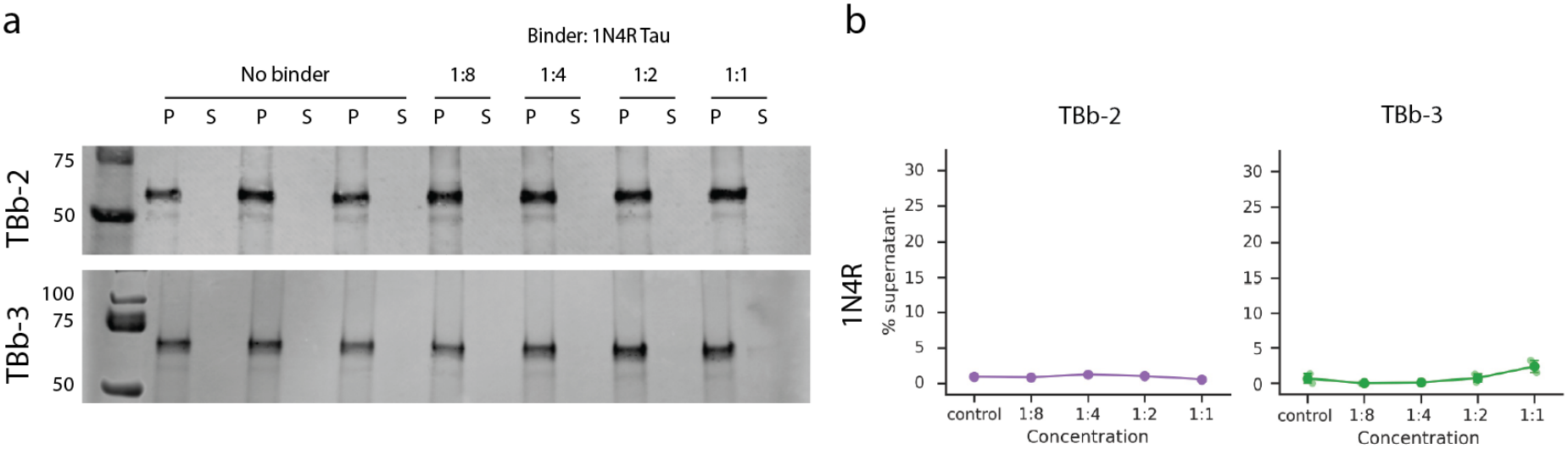
Dissolution results for PHF6* binders. **a**, Representative western blots of heparin-induced 1N4R tau aggregates treated with increasing molar ratios of PHF6*-targeting binders (TBb-2 or TBb-3) to tau (binder:tau 1:8, 1:4, 1:2, 1:1). Solution (S) and aggregated (P) fractions were separated by centrifugation. **b**, Release of 1N4R or 2N4R tau into solution from heparin-induced aggregates quantified by densitometric analysis of the supernatant fraction as a percentage of total protein (supernatant + pellet). No dissolution was observed for these two binders in this model of recombinant tau aggregation.

**Extended Data Fig. 6.**
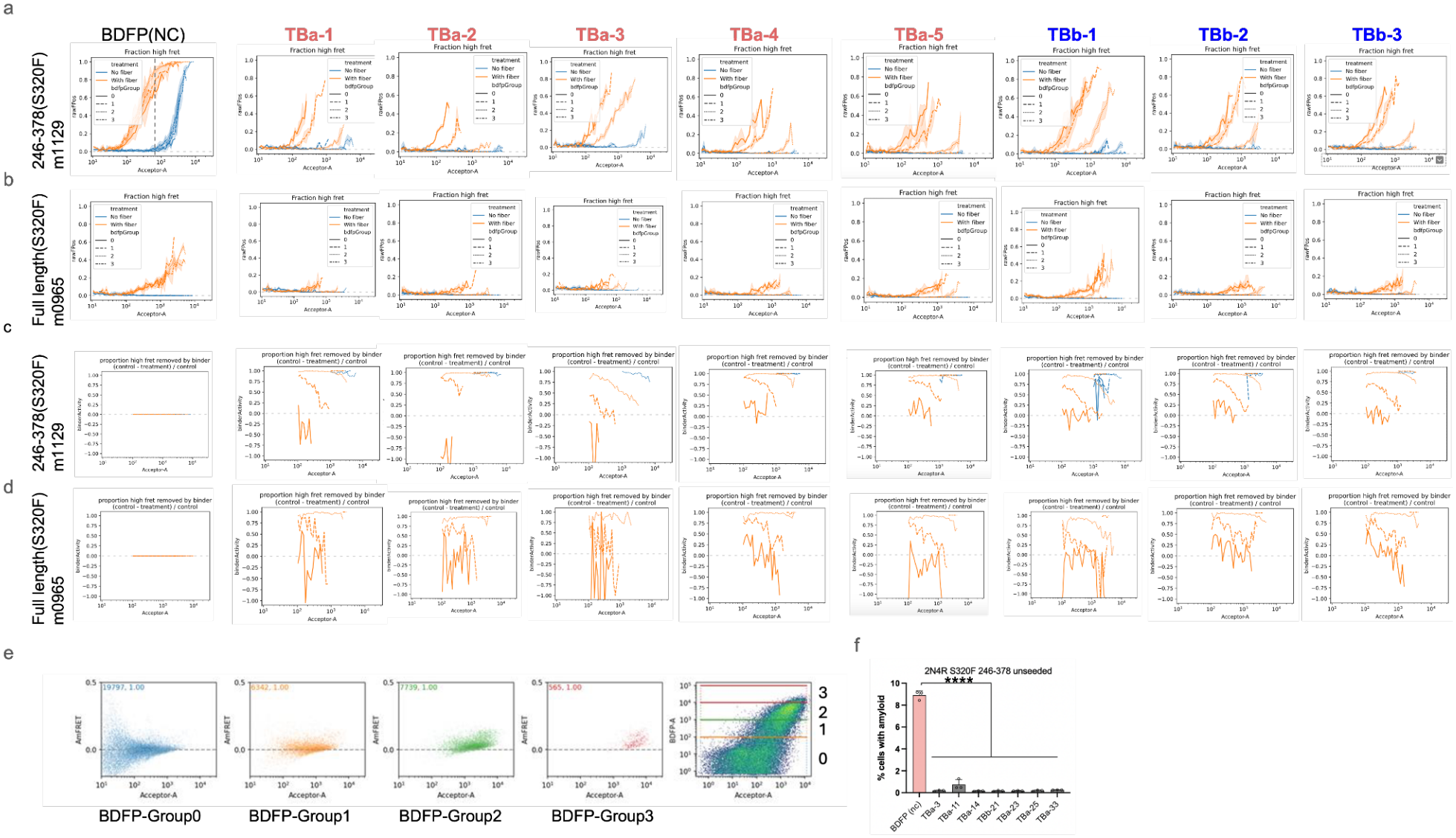
Co-expression-resolved DAmFRET analysis of binder activity. **a**,**b**, Fraction of cells in the high-FRET (amyloid-containing) population as a function of intracellular tau expression (Acceptor-A), shown for each binder in the absence (blue) and presence (orange) of sonicated preformed fibril seed. Line styles denote binder expression bins (BDFPGroup0-3, increasing binder level). **a**, S320F repeat domain (residues 246-378) **b**, full-length 2N4R S320F tau. The dashed vertical line marks the tau expression threshold above which the repeat domain aggregates at detectable rate also in the absence of seed. BDFP is the non-binding control (NC). **c**,**d**, Binder activity, expressed as the proportion of the high-FRET population removed relative to the non-binding control (control-treatment)/control plotted against tau expression. **c**, repeat domain **d**, full-length tau. **e**, Gating by binder expression level, related to Figure 4C. Binders were expressed from a doxycycline-inducible construct in which BDFP1.6 is co-translated with the binder through tandem P2A sites, so BDFP fluorescence (BDFP-A) reports how much binder a cell expresses. Right, BDFP-A versus Acceptor-A for all cells in the well; horizontal lines mark the gates defining groups 0–3, where group 0 has the lowest BDFP signal and includes cells not expressing binder, and group 3 the highest. Left, AmFRET versus Acceptor-A for the cells in each group. Each point is a single cell: Acceptor-A reports mEos3.2 fluorescence from the tau–mEos3.2 fusion, a proxy for intracellular tau concentration, and AmFRET reports tau self-assembly. The number at the top left of each plot gives the cell count for that group. The same gating was applied to all wells and defines the bdfpGroup traces in a–d. f. Inhibition of fibril formation for 2N4R S320F 246-378 unseeded.

**Extended Data Fig. 7.**
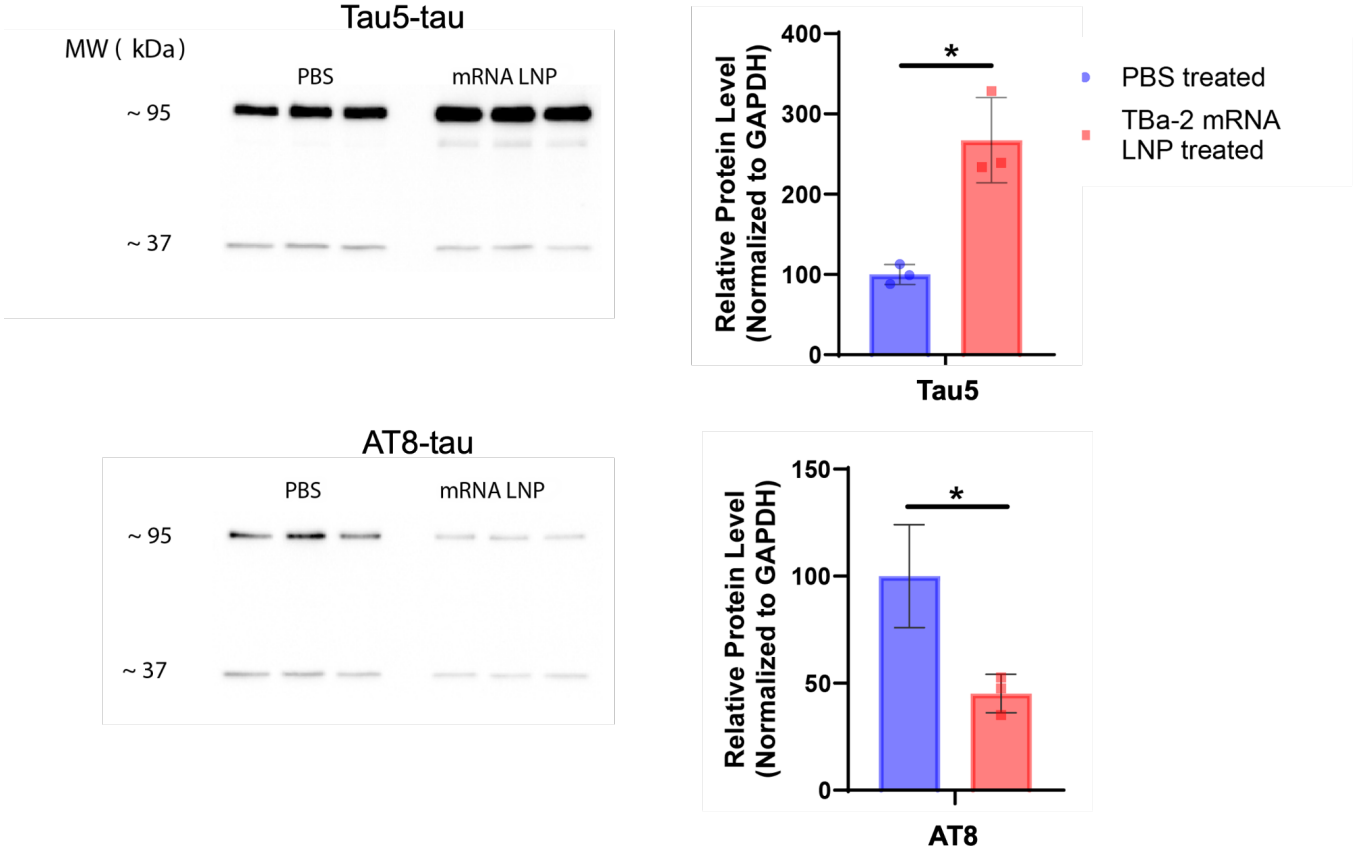
Independent replication of TBa-2 mRNA–LNP effects on tau in solution. Western blots of the RIPA-soluble fraction from Dox-induced cells treated with PBS or TBa-2 mRNA LNP. An independent repeat of the experiment in Fig. 4h, showing the same directional changes: Tau5 increased (p = 0.0269) and AT8 decreased (p = 0.0451).

## Supplementary Tables

**Supplementary Table 1.**
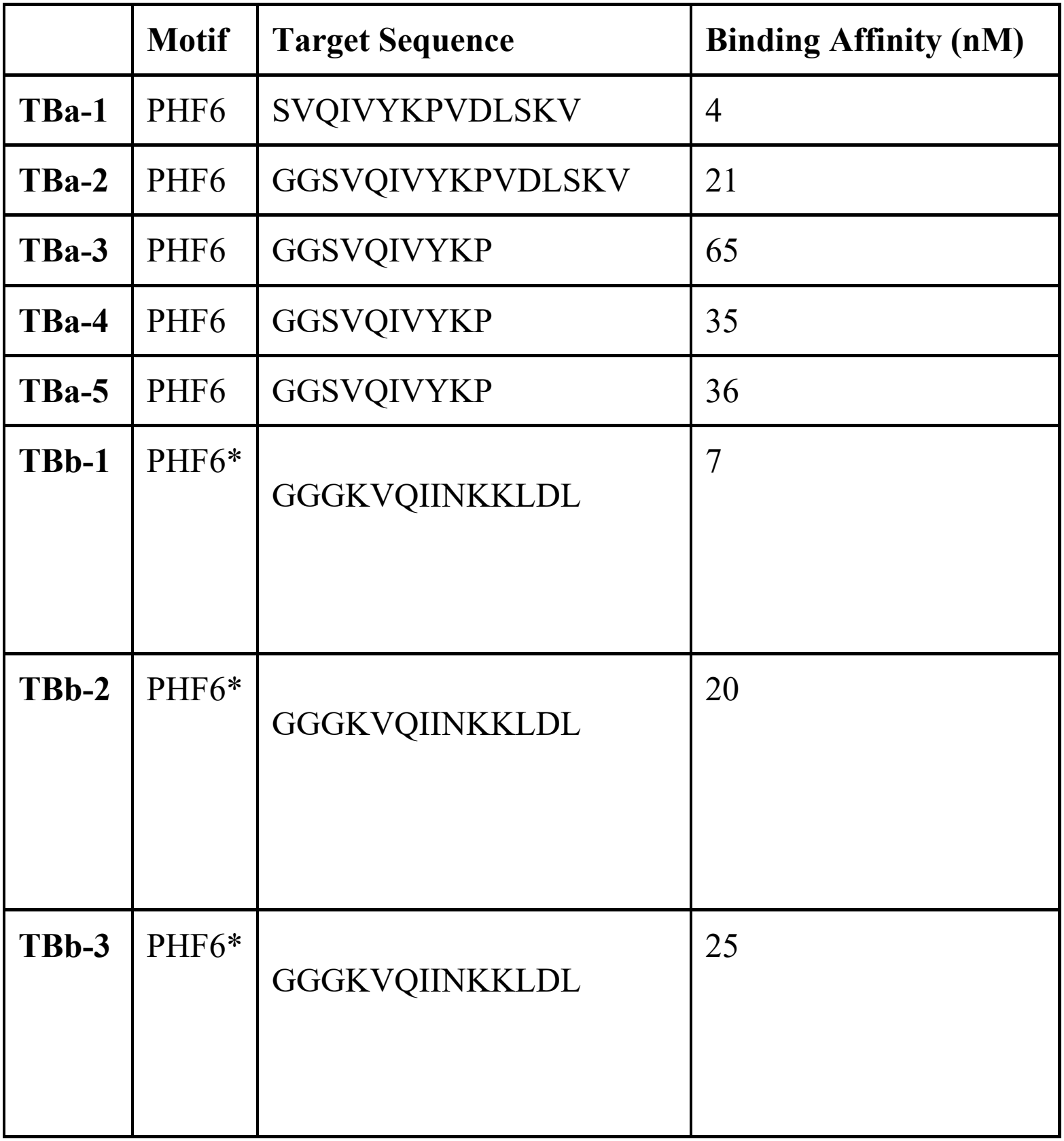
Tau binders and their target sequences/ binding affinities.

**Supplementary Table 2.** Biolayer interferometry global kinetic fitting parameters.

|  | K<sub>D</sub> (nM) | k<sub>on</sub> (M<sup>-1</sup>s<sup>-1</sup>) | k<sub>off</sub> (s<sup>-1</sup>) | R<sup>2</sup> |
|---|---|---|---|---|
| **TBa-1** | 4 | 4.19×10<sup>5</sup> | 1.68×10<sup>−3</sup> | 0.9920 |
| **TBa-2** | 21 | 5.85×10<sup>3</sup> | 1.23×10<sup>−4</sup> | 0.9988 |
| **TBa-3** | 65 | 8.13×10<sup>2</sup> | 5.29×10<sup>−5</sup> | 0.9867 |
| **TBa-4** | 35 | 2.26×10<sup>4</sup> | 7.91×10<sup>−4</sup> | 0.9950 |
| **TBa-5** | 36 | 2.17×10<sup>4</sup> | 7.82×10<sup>−4</sup> | 0.9974 |
| **TBb-1** | 7 | 4.05×10<sup>4</sup> | 2.83×10<sup>−4</sup> | 0.9974 |
| **TBb-2** | 20 | 3.34×10<sup>4</sup> | 6.69×10<sup>−4</sup> | 0.9902 |
| **TBb-3** | 25 | 1.92×10<sup>4</sup> | 4.79×10<sup>−4</sup> | 0.9982 |

**Supplementary Table 3:** Crystallographic data collection and refinement statistics.

|  | TBa-4 | TBb-1 | TBa-5 |
|---|---|---|---|
| **Data collection** |  |  |  |
| Space group | *P 1* | *P 3<sub>2</sub> 2 1* | *P 4<sub>1</sub> 2<sub>1</sub> 2* |
| Cell dimensions |  |  |  |
| *a*, *b*, *c* (Å) | 44.13, 45.07, 51.62 | 81.73, 81.73, 41.23 | 43.19, 43.19, 122.27 |
| α, β, γ (°) | 97.4, 104.28, 109.85 | 90, 90, 120 | 90, 90, 90 |
| Resolution (Å) | 41.29 - 2.38 (2.51 - 2.38) | 40.87 - 2.35 (2.43 - 2.35) | 43.19 - 2.04 (2.10 - 2.04) |
| *R*<sub>merge</sub> | 0.298 (1.385) | 0.237 (4.621) | 0.134 (2.025) |
| *I* / σ*I* | 2.1 (0.8) | 9.2 (1.3) | 17.9 (1.8) |
| Completeness (%) | 98.7 (98.1) | 100.0 (100.0) | 100.0 (99.6) |
| Redundancy | 3.7 (3.6) | 20.2 (20.9) | 24.1 (25.5) |
| CC<sub>1/2</sub> | 0.970 (0.544) | 0.998 (0.487) | 0.999 (0.926) |
| **Refinement** |  |  |  |
| Resolution (Å) | 41.29 - 2.38 (2.47 - 2.38) | 40.87 - 2.35 (2.53 - 2.35) | 40.72 - 2.04 (2.20 - 2.04) |
| Unique No. reflections | 13955 (1388) | 6841 (1335) | 13946 (2641) |
| *R*<sub>work</sub> / *R*<sub>free</sub> | 0.2531 (0.3092) /0.3122 (0.4001) | 0.2295 (0.2987)/ 0.2875 (0.3437) | 0.2152 (0.3117)/ 0.2687 (0.3405) |
| No. atoms |  |  |  |
| Protein | 3392 | 1235 | 769 |
| Ligand/ion | n/a | 43 | 17 |
| Water | 91 | 20 | 4 |
| *B*-factors |  |  |  |
| Protein | 23 | 68 | 57 |
| Ligand/ion | n/a | 74 | 74 |
| Water | 20 | 60 | 65 |
| R.m.s. deviations |  |  |  |
| Bond lengths (Å) | 0.005 | 0.006 | 0.004 |
| Bond angles (°) | 0.870 | 0.730 | 0.550 |

\*Single Crystal used for each data collection. \*Values in parentheses are for the highest-resolution shell.

**Supplementary Table 4.**
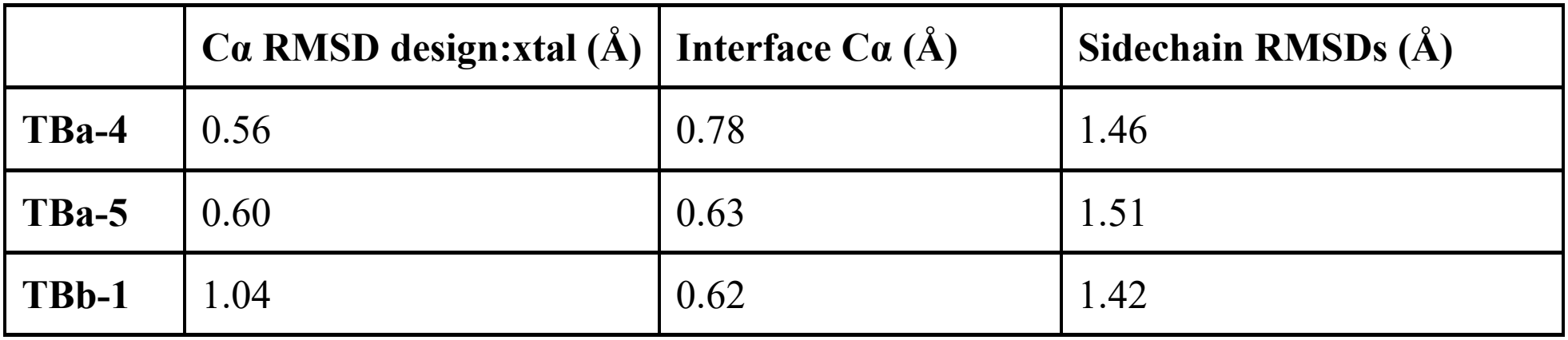
Cα and sidechain RMSDs between designed models and crystal structures.

**Supplementary Table 5.** Solubility-fusion constructs used for the peptide targets.

| **Peptide of Interest (POI)** | **Sequence** |
|---|---|
| TauR3 | VQIVYKP |
| TauR2-ext | GGKVQIINKKLDLSNVQSKC |
| TauR3-ext | GGSVQIVYKPVDLSKVTSKCG |
| TTRbeta3 | INVAVHVFRK |
| TTRbeta5 | EGIYKVEIDT |
| Amyloid-β | SNKGAIIGLMV |
| Amylin | KCNTATCATQRLANFLVHSSNNFGAILSSTNVGSNTY |
| α-synuclein | TKEQVTNVGGAVVTGVTAVAQKTVEGAGSIAAATGFVKKD |
| TMEM106B | KRTIYLNITN |
| Prion (182-189) | VNITKQH |
| Prion(115-135) | AAAAGAVVGGLGGYMLGSAMS |
| Prion(144-165) | EDRYYRENMHRYPNQVYYRP |
| Transthyretin | EHAEVVFTAND |
| TDP43 | MNFGAFSINGP |
| Tau | QEFEVME |
| Serum_amyloid_A | RSFFSFLGEAF |
| Blank control | N/A |
| Ubiquitin | MQIFVKTLTGKTITLEVEPSDTIENVKAKIQDKEGIPPDQQRLIFAGKQLEDGRTLSDYNIQKESTLHLVLRLRGG |
| GB1 | TYKLILNGKTLKGETTTEAVDAATAEKVFKQYANDNGVDGEWTYDDATKTFTVTE |
| PAS linker | SGASPAAPAPASPAAPAPSAPAAGS |
| Avi tag | GGGLNDIFEAQKIEWHE |

POI were expressed in the above constructs for stabilization of the aggregation-prone motif with minimal steric hindrance. The avi tag was used to biotinylate for BLI experiments and the 6xHis tag for IMAC purification purposes.

**Supplementary Table 6.** Tau constructs.

| **Name** | **Sequence** |
|---|---|
| 2N4R | MAEPRQEFEVMEDHAGTYGLGDRKDQGGYTMHQDQEGDTDAGLKESPLQTPTEDGSEEPGSETSDAKSTPTAEDVTAPLVDEGAPGKQAAAQPHTEIPEGTTAEEAGIGDTPSLEDEAAGHVTQARMVSKSKDGTGSDDKKAKGADGKTKIATPRGAAPPGQKGQANATRIPAKTPPAPKTPPSSGEPPKSGDRSGYSSPGSPGTPGSRSRTPSLPTPPTREPKKVAVVRTPPKSPSSAKSRLQTAPVPMPDLKNVKSKIGSTENLKHQPGGGKVQIINKKLDLSNVQSKCGSKDNIKHVPGGGSVQIVYKPVDLSKVTSKCGSLGNIHHKPGGGQVEVKSEKLDFKDRVQSKIGSLDNITHVPGGGNKKIETHKLTFRENAKAKTDHGAEIVYKSPVVSGDTSPRHLSNVSSTGSIDMVDSPQLATLADEVSASLAKQGL |
| 1N4R | MAEPRQEFEVMEDHAGTYGLGDRKDQGGYTMHQDQEGDTDAGLKESPLQTPTEDGSEEPGSETSDAKSTPTAEAEEAGIGDTPSLEDEAAGHVTQARMVSKSKDGTGSDDKKAKGADGKTKIATPRGAAPPGQKGQANATRIPAKTPPAPKTPPSSGEPPKSGDRSGYSSPGSPGTPGSRSRTPSLPTPPTREPKKVAVVRTPPKSPSSAKSRLQTAPVPMPDLKNVKSKIGSTENLKHQPGGGKVQIINKKLDLSNVQSKCGSKDNIKHVPGGGSVQIVYKPVDLSKVTSKCGSLGNIHHKPGGGQVEVKSEKLDFKDRVQSKIGSLDNITHVPGGGNKKIETHKLTFRENAKAKTDHGAEIVYKSPVVSGDTSPRHLSNVSSTGSIDMVDSPQLATLADEVSASLAKQGL |
| tau304-380_C322S | MGSVQIVYKPV-DLSKVTSKSGSL-GNIHHKPGGGQ-VEVKSEKLDFKDRV-QSKIGSLDNITH-VPGGGNKKIE-THKLTFRE |
| tauS320F repeat domain | APVPMPDLKNVKSKIGSTENLKHQPGGGKVQIINKKLDLSNVQSKCGSKDNIKHVPGGGS<br>VQIVYKPVDLSKVTFKCGSLGNIHHKPGGGQVEVKSEKLDFKDRVQSKIGSLDNITHVPG<br>GGNKKIETHKLTF |
| tauS320F | MAEPRQEFEVMEDHAGTYGLGDRKDQGGYTMHQDQEGDTDAGLKESPLQTPTEDGSEEPGSETSDAKSTPTAEDVTAPLVDEGAPGKQAAAQPHTEIPEGTTAEEAGIGDTPSLEDEAAGHVTQARMVSKSKDGTGSDDKKAKGADGKTKIATPRGAAPPGQKGQANATRIPAKTPPAPKTPPSSGEPPKSGDRSGYSSPGSPGTPGSRSRTPSLPTPPTREPKKVAVVRTPPKSPSSAKSRLQTAPVPMPDLKNVKSKIGSTENLKHQPGGGKVQIINKKLDLSNVQSKCGSKDNIKHVPGGGSVQIVYKPVDLSKVTFKCGSLGNIHHKPGGGQVEVKSEKLDFKDRVQSKIGSLDNITHVPGGGNKKIETHKLTFRENAKAKTDHGAEIVYKSPVVSGDTSPRHLSNVSSTGSIDMVDSPQLATLADEVSASLAKQGL |
| tauP301S repeat domain | APVPMPDLKNVKSKIGSTENLKHQPGGGKVQIINKKLDLSNVQSKCGSKDNIKHVSGGGS<br>VQIVYKPVDLSKVTSKCGSLGNIHHKPGGGQVEVKSEKLDFKDRVQSKIGSLDNITHVPG<br>GGNKKIETHKLTF |

**Supplementary Table 7.** Statistical analysis of western blot disaggregation experiment.

| Binder | Mean slope | sd slope | # blots | t stat | p value |
|---|---|---|---|---|---|
| TBa-2 | 0.083 | 0.060 | 3 | 2.40 | 0.137 |
| TBa-3 | 0.078 | 0.030 | 4 | 5.16 | 0.014 |
| TBa-1 | 0.011 | 0.036 | 3 | 0.56 | 0.631 |
| TBb-2 | 0.031 | 0.039 | 2 | 1.12 | 0.461 |
| TBb-3 | -0.001 | 0.005 | 3 | -0.39 | 0.760 |

